# Analysis of small-molecule dyes reveals exploitable dark states in cryo-fluorescence imaging

**DOI:** 10.64898/2026.12.23.772953

**Authors:** Paulina S. Kaas, Ana C. B. Rodrigues, Julia Grigorjew, Simon Fromm, Eleonora Perego, Euan Pyle, Jonas Hellgoth, Claire Deo, Timo Zimmermann

**Affiliations:** Cell Biology and Biophysics Unit, European Molecular Biology Laboratory (EMBL), Heidelberg, Germany; EMBL Imaging Centre, European Molecular Biology Laboratory (EMBL), Heidelberg, Germany; Molecular and Structural Biology Unit, European Molecular Biology Laboratory (EMBL), Heidelberg, Germany; Collaboration for Joint PhD Degree Between EMBL and Heidelberg University, Faculty of Biosciences, Heidelberg, Germany; Department of Fundamental Chemistry, Institute of Chemistry, University of São Paulo, São Paulo, Brazil

## Abstract

Although the formation of non-fluorescent (dark) states can significantly affect fluorescence microscopy of cryogenic samples, the underlying fluorophore photophysics remain poorly understood. Using transient state (TRAST) imaging on a commercial cryo-confocal microscope, we systematically characterised 18 fluorescein- and rhodamine-derived fluorophores in vitrified samples under realistic imaging conditions. Structurally diverse fluorophores exhibited pronounced dark-state shelving, reaching fluorescence contrasts above 85% at low excitation irradiances. As room-temperature triplet-state parameters proved insufficient to predict cryogenic shelving, we used TRAST to quantify triplet-state lifetimes directly in vitrified samples, revealing substantially prolonged lifetimes upon vitrification. Further photophysical characterisation identified altered fluorescence brightness upon vitrification. Together, these findings establish a photophysical basis for optimising confocal cryo-imaging and potentially exploiting reversible dark-state shelving for super-resolution cryo-correlative light and electron microscopy at liquid-nitrogen temperatures.

## Main

Cryogenic correlative light and electron microscopy (cryo-CLEM) combines the molecular specificity of fluorescence microscopy with the structural resolution of cryo-electron tomography (cryo-ET), enabling the localisation of molecules of interest within their native, hydrated cellular environment.^1–3^ However, the substantial resolution mismatch by orders of magnitude between cryogenic fluorescence microscopy (>250 nm) and cryo-ET (<5 nm) limits the precision with which fluorescence signals can be assigned to ultrastructural features. Although several super-resolution approaches have been adapted to cryogenic conditions, their implementation remains challenging. Structured illumination microscopy offers a limited resolution enhancement, while single-molecule localisation microscopy can require prolonged acquisition times.^4–8^ Furthermore, approaches relying on molecular diffusion or exchange, such as DNA-PAINT, are incompatible with vitrified samples,^9^ and the high excitation irradiances required for stimulated emission depletion microscopy risk local heating and devitrification.^10–12^

While vitrification restricts several photophysical processes exploited in conventional super-resolution microscopy, it may also favour alternative mechanisms for generating fluorescence contrast. For instance, restricted molecular mobility, temperature-dependent changes in relaxation pathways and reduced oxygen-mediated quenching can promote the accumulation of long-lived non-fluorescent states.^1,13,14^ Such states form the basis of ground-state depletion (GSD) microscopy, in which spatially selective dark-state shelving is used to confine fluorescence emission beyond the diffraction limit.^15,16^ At room temperature (RT), the application of this approach to organic fluorophores has been limited by the efficiency of dark-state population and the short lifetimes of these states.^17–19^ Stabilising transient dark states under cryogenic conditions may alleviate these limitations, offering an alternative approach to cryo-SRM. However, the extent and kinetics of dark-state shelving in small-molecule fluorophores have not been systematically characterised in vitrified biological samples, largely because probing transient dark states under cryogenic conditions is technically challenging. Conventional approaches, such as fluorescence correlation spectroscopy (FCS), rely on molecular diffusion for robust dark-state characterisation, which is precluded by molecular immobilisation upon vitrification. Transient state (TRAST) imaging overcomes this limitation by probing dark-state populations through modulation of the excitation duration, enabling their characterisation directly in vitrified biological samples.

### Principle of cryo-TRAST imaging

To investigate dark-state dynamics directly in vitrified cells under realistic imaging conditions, we applied transient-state (TRAST) imaging^20–22^ on a commercial cryo-confocal microscope. TRAST exploits the dependence of time-averaged fluorescence emission on the duration of excitation. During illumination, fluorophores can accumulate in transient non-fluorescent states, resulting in a progressive decrease in fluorescence emission towards a steady-state level (Fig. 1c,d). Varying the duration of excitation therefore provides information about the extent and kinetics of dark-state accumulation. In a laser-scanning confocal microscope, the effective excitation duration can be varied through the pixel dwell time by adjusting the scanning speed applied to the excitation beam (Fig. 1e). Fluorescence emission levels can then be compared after normalising the collected signal to the (dwell) time it took to collect it.

**Fig. 1.**
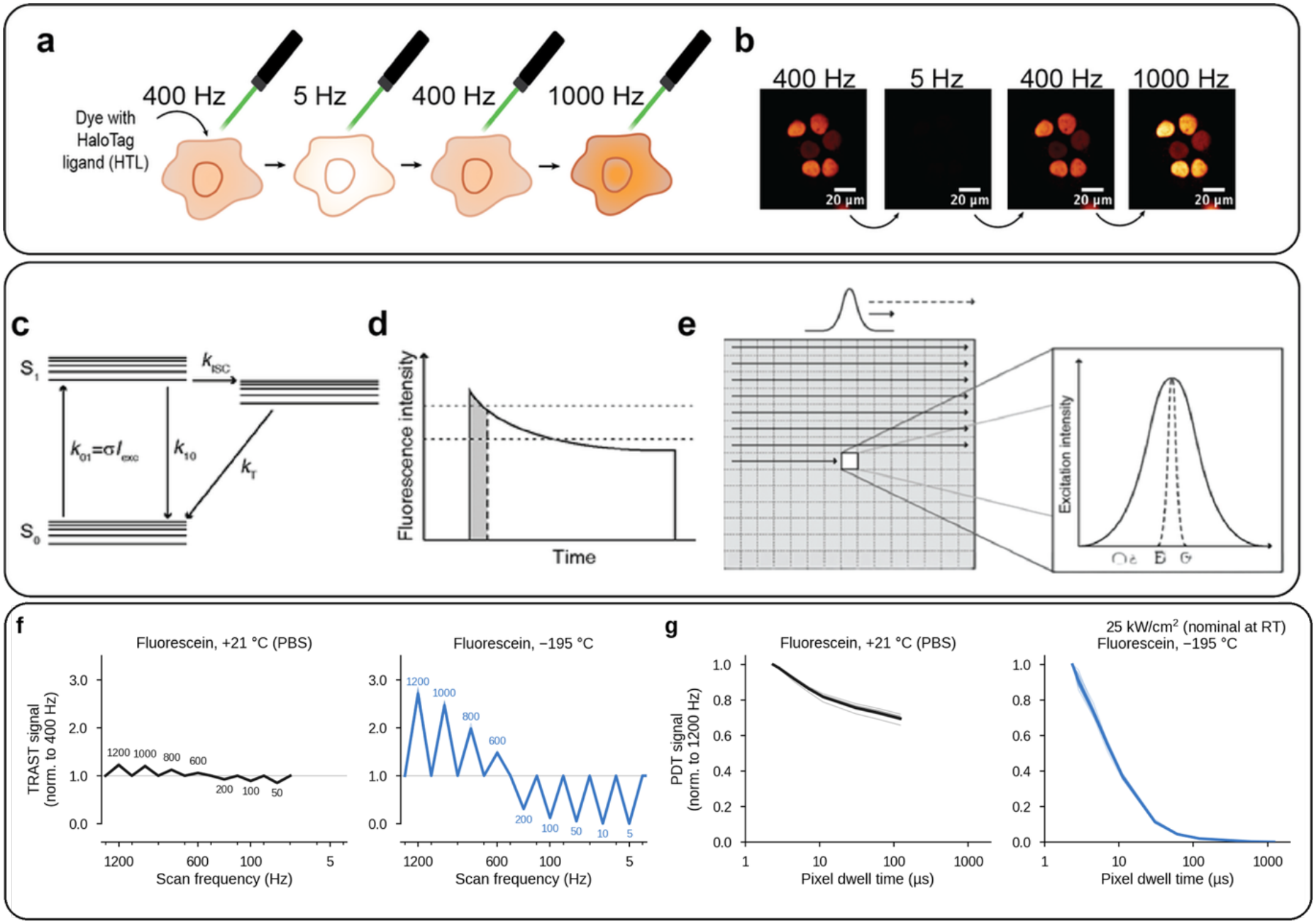
Principle of cryo-TRAST imaging in vitrified cells. **a**, Schematic of a TRAST acquisition series. HaloTag-expressing cells labelled with dye-HaloTag ligands are repeatedly imaged at varying scan frequencies, interleaved with 400 Hz reference frames. **b**, Corresponding fluorescence images of labelled nuclei. Slow scanning (5 Hz) promotes dark-state accumulation, whereas fast scanning (1000 Hz) increases fluorescence relative to the 400 Hz reference. Image intensities are shown normalised to the different pixel dwell times. Scale bars, 20 µm. **c**, Simplified Jablonski diagram with excitation (*k*_01_ = σ*I*_exc_), fluorescence decay (*k*_10_), intersystem crossing (*k*_ISC_) and triplet decay (*k*_T_). **d**, Fluorescence decreases towards a steady-state level during excitation as dark states accumulate. **e**, In confocal scanning, the pixel dwell time determines the effective excitation pulse length (**c** to **e** adapted from refs^20,21^). **f**, TRAST curves of fluorescein at +21 °C and −195 °C (PBS at RT and vitrified cells; the series of Fig. 2, n = 7 and 11 repetitions; thin lines, repetitions; thick lines, mean), normalised to the 400 Hz reference frames (each frame divided by the mean of the neighbouring 400 Hz frames, so that all reference frames equal 1). **g**, Corresponding fluorescence intensities plotted against pixel dwell time, normalised to the 1200 Hz value, at 25 kW/cm² (nominal at RT).

We implemented TRAST by repeatedly imaging the same field of view at different scanning frequencies, ranging from 1200 to 5 Hz, corresponding to calculated pixel dwell times of approximately 2.7 µs to 640 µs. Measurements were performed on U2OS cells expressing a nuclear-localised HaloTag fusion protein, labelled with various dye-HaloTag ligand (HTL) conjugates (Fig. 1a,b). All measurements used pulsed white-light laser (WLL) excitation. To distinguish reversible dark-state shelving from irreversible photobleaching and signal drift, each test frequency was bracketed by reference images acquired at 400 Hz. Fluorescence intensities were normalised to the mean of the neighbouring reference images and subsequently plotted as a function of pixel dwell time (Fig. 1f,g). Because every test frame is divided by the mean of its two neighbouring 400 Hz frames, all 400 Hz reference frames equal 1 and lie on one horizontal line in the TRAST curves (Fig. 1f). This removes slow intensity changes such as photobleaching or drift, but also any dark-state population that persists into the next reference frame, which is visible only before normalisation (Extended Data Fig. 1d–h). We define the shelving contrast as the relative decrease in fluorescence intensity (in per cent) between the shortest and longest probed dwell times.

The principle of cryo-TRAST is illustrated using fluorescein-diacetate-HTL, a cell-permeant precursor whose two acetate esters are cleaved by intracellular esterases^23^ to yield the fluorescent fluorescein-HTL (hereafter fluorescein) as a representative example (Fig. 1f,g). At RT (+21 °C), fluorescence intensity showed relatively little dependence on pixel dwell time. In vitrified cells (−195 °C), however, fluorescence decreased markedly with increasing dwell time, reaching less than 1% of its initial intensity at the longest dwell times. Conversely, fluorescence intensities at the shortest dwell times exceeded those of the 400 Hz reference images by approximately 2.7-fold. The recovery of fluorescence in the 400 Hz reference frames between consecutive test frequencies demonstrates the full reversibility of the observed shelving.

## Results

### A panel of dyes across the visible spectrum shelves efficiently in cryo

We screened 18 HaloTag ligand dyes, mostly Janelia Fluor (JF) dyes complemented by in-house compounds (Extended Data Tables 1 and 2)^24–30^. Each dye was measured in phosphate-buffered saline (PBS), in an oxygen-scavenging glucose oxidase/catalase buffer (Glox) and in cells vitrified by plunge-freezing. Figure 2 shows a selection of dyes that combine high cryogenic contrast with enough signal for imaging: fluorescein, rhodol JF503, carbofluorescein F3CFl, rhodamine JF571, thiorhodamine JF593 and Si-rhodamines JF635 and EF-Red (structures in Supplementary Fig. 1). Together, they span emission from green to far red. EF-Red was too dim at RT to be measured by TRAST and is therefore shown in vitrified cells only.

**Fig. 2.**
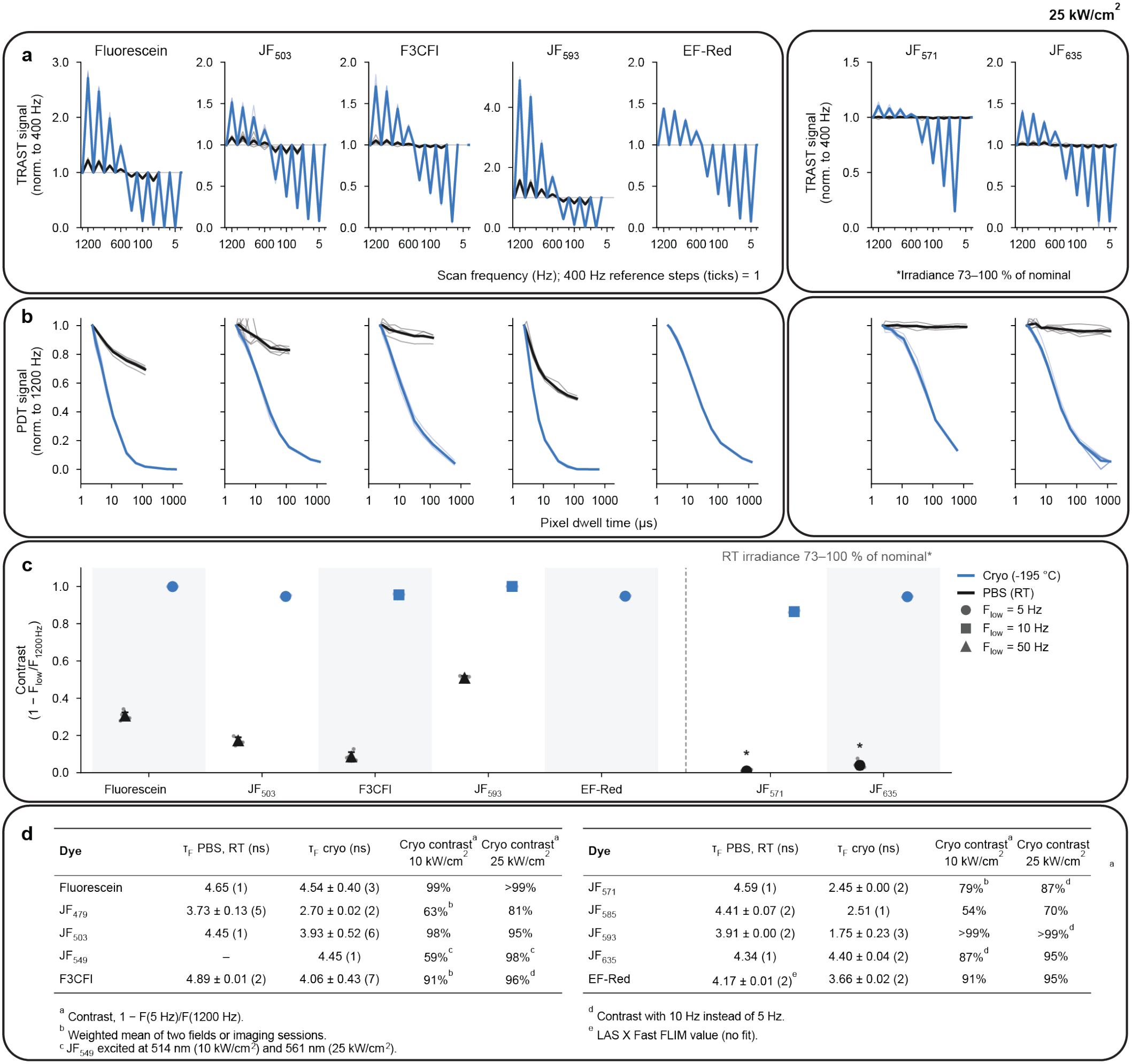
Dyes across the visible spectrum shelve efficiently in vitrified cells. **a**, TRAST curves normalised to the 400 Hz reference frames (as in Fig. 1f). **b**, Corresponding fluorescence intensities plotted against pixel dwell time and normalised to the 1200 Hz value. **c**, Shelving contrast calculated between the highest and lowest scan frequencies (mean ± s.d.; individual repetitions shown as points). Marker shapes indicate the lowest scan frequency (circles, 5 Hz; squares, 10 Hz; triangles, 50 Hz). Measurements in **a–c** were performed in PBS at RT (black) and in vitrified cells (blue) at 25 kW/cm² (nominal at RT). Thin lines represent individual repetitions; thick lines represent means. EF-Red was insufficiently fluorescent for TRAST measurements at RT. Molecular structures, measurements in oxygen-depleted buffer and measurements at 10 kW/cm² are shown in Supplementary Figs. 1, 2 and 3, respectively. **d**, Intensity-weighted mean fluorescence lifetimes (τF) at RT and in vitrified cells (mean ± s.d.; number of images in parentheses) and cryogenic shelving contrasts at 10 and 25 kW/cm².

At RT, all dyes showed little to moderate shelving within the probed dwell-time range, while oxygen depletion increased shelving to intermediate levels (Supplementary Fig. 2), consistent with reduced oxygen-mediated quenching of triplet states. In vitrified cells, all seven dyes shown in Fig. 2a-c reached fluorescence contrasts of at least 87% at 25 kW/cm² (Fig. 2c,d), while all but JF571 (79%) exceeded 85% already at 10 kW/cm² (Fig. 2d; Supplementary Fig. 3), indicating pronounced dark-state accumulation at long dwell times. Under cryogenic conditions, shelving occurred at shorter dwell times, such that substantial dark-state populations had already accumulated at the 400 Hz reference. Consequently, faster scanning increased photon yield, whereas slower scanning or higher irradiance promoted further dark-state accumulation. In contrast, other dyes showed less shelving within the probed dwell-time range under similar conditions (Extended Data Table 2) and were not further characterised.

### Influence of dye structure on cryogenic shelving

The screening panel did not reveal a common structural feature among dyes exhibiting pronounced cryogenic shelving. We therefore compared two sets of structurally related dyes to investigate the influence of individual structural elements. The first group comprised JF479, JF525 and JF585, which share 3,3-difluoroazetidine substituents but differ in their bridging atom (nitrogen, oxygen and carbon, respectively). The second comprised oxygen-bridged dyes with different substituents on the xanthene core (fluorescein and the rhodamines JF549, JF571, as well as JF525 from the previous set, Fig. 3).

**Fig. 3.**
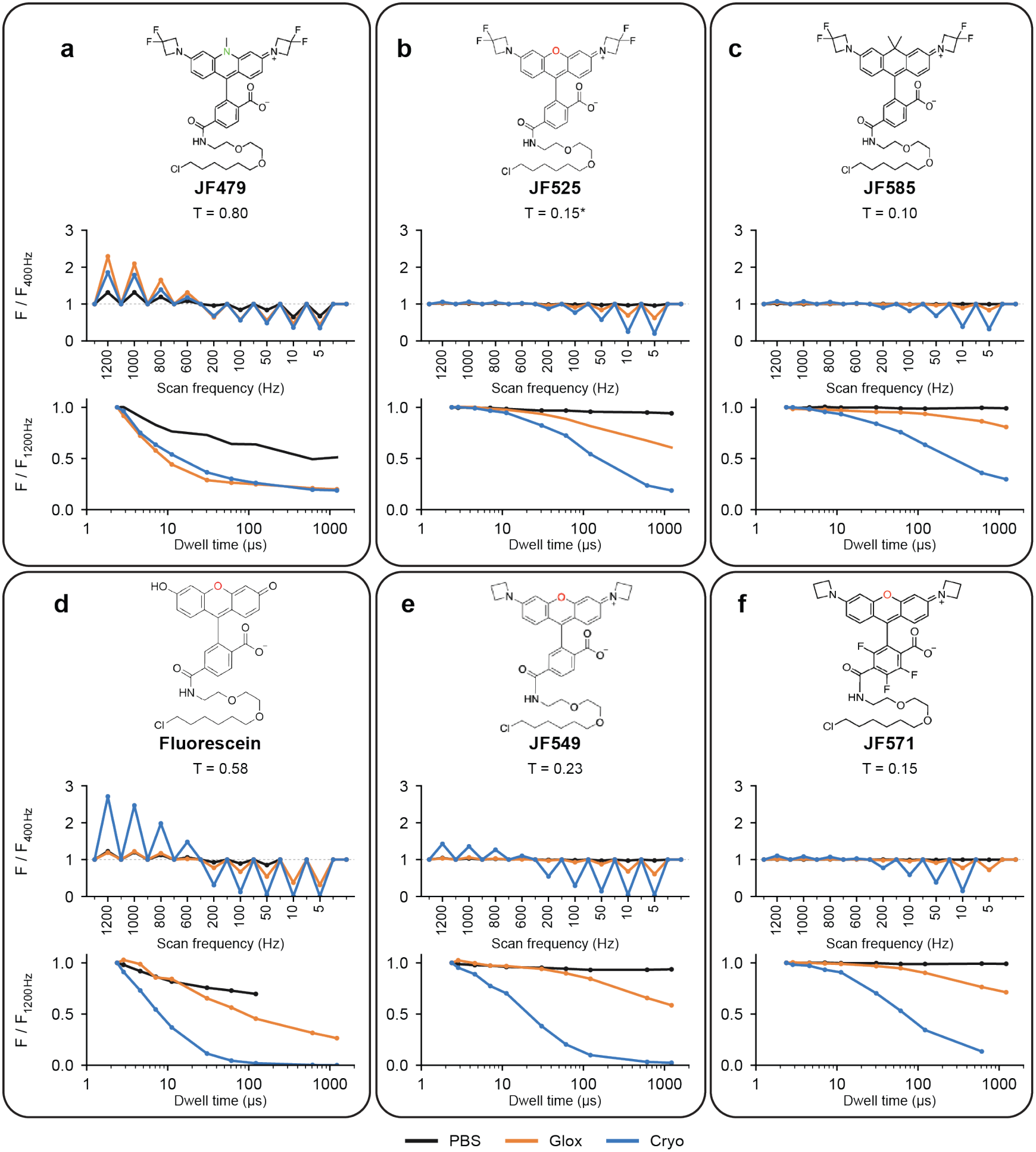
Bridging atom and substituents both change shelving at RT and in cryo. Dyes with 3,3-difluoroazetidine substituents and different bridging atoms: **a**, JF479 (nitrogen^26^); **b**, JF525 (oxygen^25^); **c**, JF585 (carbon^25,26^). Oxygen-bridged dyes with different substituents: **d**, fluorescein (diacetylated); **e**, JF549 (azetidine^24^); **f**, JF571 (azetidine with a trifluorinated pendant phenyl ring^26^). From top: structure, with the RT triplet amplitude from FCS in solution at nominal 25 kW/cm, TRAST curve normalised to the 400 Hz reference steps (mean of 3-12 repetitions); fluorescence against calculated pixel dwell time (Methods), normalised to the 1200 Hz step. Black, PBS; orange, Glox; blue, vitrified cells. JF549 in cryo was excited at 561 nm; the cryo series of JF571 ends at 10 Hz and the PBS series of fluorescein at 50 Hz.

The first panel highlights the relevance of the central isoelectronic substitution^26^. JF479 shows a large increase in triplet population and dark-state shelving at room temperature, making it one of the highest-shelving dyes in the absence of oxygen. In the cryogenic regime, however, JF479 shelves less than in oxygen-depleted buffer at RT, as explained in subsequent sections, making it one of the weakest shelving dyes under cryogenic conditions. While not shown in the comparison in Fig. 3, a remarkable difference in shelving behaviour can also be observed between JF571 and JF593 (Fig. 2a–c; Supplementary Fig. 1), two fluorophores that differ only in their bridging atoms: oxygen (JF571) and sulphur (JF593).

The second panel compares fluorescein (obtained after cleavage of the two acetyl esters (–OAc) of fluorescein-diacetate-HTL by intracellular esterases^31^) with rhodamines appended either with azetidines (JF549, JF571) or 3,3-difluoro azetidines (JF525). Rhodamines display a spectral redshift, as previously described^24,25^, but also a noticeable decrease in dark-state shelving. The latter is consistent with the lower triplet yields of the rhodamines (as reported for JF549 ^32^) compared with fluorescein at RT, suggesting that these structural modifications also affect the efficiency of triplet-state formation. Furthermore, JF525 appears to show reduced triplet yield compared with the non-fluorinated azetidines (JF549) and the aryl fluorides (JF571).

Beyond differences in overall shelving extent, even subtle structural modifications were associated with distinct TRAST curve profiles, reflecting differences in the dwell-time dependence of fluorescence emission. Within the respective dye groups, fluorescein and JF479 built up darkstate populations already at short pixel dwell times, whereas JF571 and JF585 exhibited no shelving in this regime. At longer dwell times, all four dyes exhibit reduced fluorescence intensities, although the transition occurred at different rates. For triplet-mediated shelving, the rate of dark-state accumulation is directly influenced by the triplet yield, with higher yields facilitating shelving at shorter excitation times.

These comparisons indicate that both the bridging atom and the substituents on the xanthene core influence dark-state shelving behaviour at cryogenic temperatures, in addition to the aryl fluoride and fluorinated azetidine moieties. However, each structural modification may simultaneously affect several photophysical properties of the chromophore, preventing isolation of the individual contributions of these structural elements. Cryogenic shelving therefore appears to reflect the combined influence of these structural elements and their associated photophysical properties. Molecular brightness, defined as the product of the molar extinction coefficient (ε) and the fluorescence quantum yield (Φ)^33^, is often used to evaluate fluorophores for light microscopy at RT. While both quantities are influenced by the molecular structure and determine the efficiency of fluorescence generation, molecular brightness alone does not appear to explain the observed differences in cryogenic shelving (Extended Data Table 1).

### Characterizing triplet state transitions

Because triplet states likely are the main contributors to the observed dark-state shelving, we characterised the room-temperature triplet populations of the fluorophore panel using fluorescence correlation spectroscopy^34^ (FCS). Measurements were performed in PBS at RT using fluorophore-HaloTag ligand conjugates bound to purified HaloTag protein, allowing both intrinsically fluorescent and fluorogenic dyes to be characterised under comparable conditions. FCS measurements were acquired at excitation irradiances of 10 and 25 kW/cm², and the resulting autocorrelation curves were fitted to extract triplet populations and triplet lifetimes (Extended Data Fig. 2; Supplementary Fig. 4; Methods). The triplet lifetime obtained for HaloTag-bound fluorescein (2.6 µs at both irradiances) was in good agreement with previously reported values for free fluorescein^18,34^. However, dark-state dynamics are strongly influenced by the local molecular environment and may change independently of the triplet yield determined at RT. For example, tetrabromo fluorescein conjugated to streptavidin has been shown to exhibit changes in triplet and fluorescence lifetimes depending on the degree of labelling of the protein, with its triplet lifetime increasing approximately tenfold upon oxygen depletion^35^. Such environmental effects on dark-state lifetimes may become particularly pronounced upon vitrification, potentially altering the relationship between RT triplet yields and dark-state accumulation under cryogenic conditions.

Using the triplet parameters obtained from FCS, we were able to accurately reproduce the experimentally measured RT TRAST profile of fluorescein through kinetic simulations (Extended Data Fig. 3). Furthermore, across the investigated fluorophore panel (n = 10 dyes, 10 kW/cm²), FCS-derived triplet populations correlated strongly with TRAST contrasts measured in immobilised samples, both in PBS (Pearson’s r = 0.93, P < 0.001) and under oxygen-depleted conditions (Glox; r = 0.98, P < 0.001). The ability to reproduce experimental TRAST profiles using independently determined FCS parameters, together with the strong correlations across the fluorophore panel, supports extracting dark-state kinetic parameters from TRAST measurements. Thus, despite differences in the molecular environment and measurement conditions, triplet populations determined in solution were highly predictive of dark-state shelving in immobilised samples at RT.

In vitrified cells, however, the strong correlation between RT triplet populations and TRAST contrasts was no longer observed (r = 0.27, P = 0.45; Fig. 4d), indicating that RT triplet parameters alone cannot predict cryogenic shelving efficiency under the measurement conditions.

**Fig. 4.**
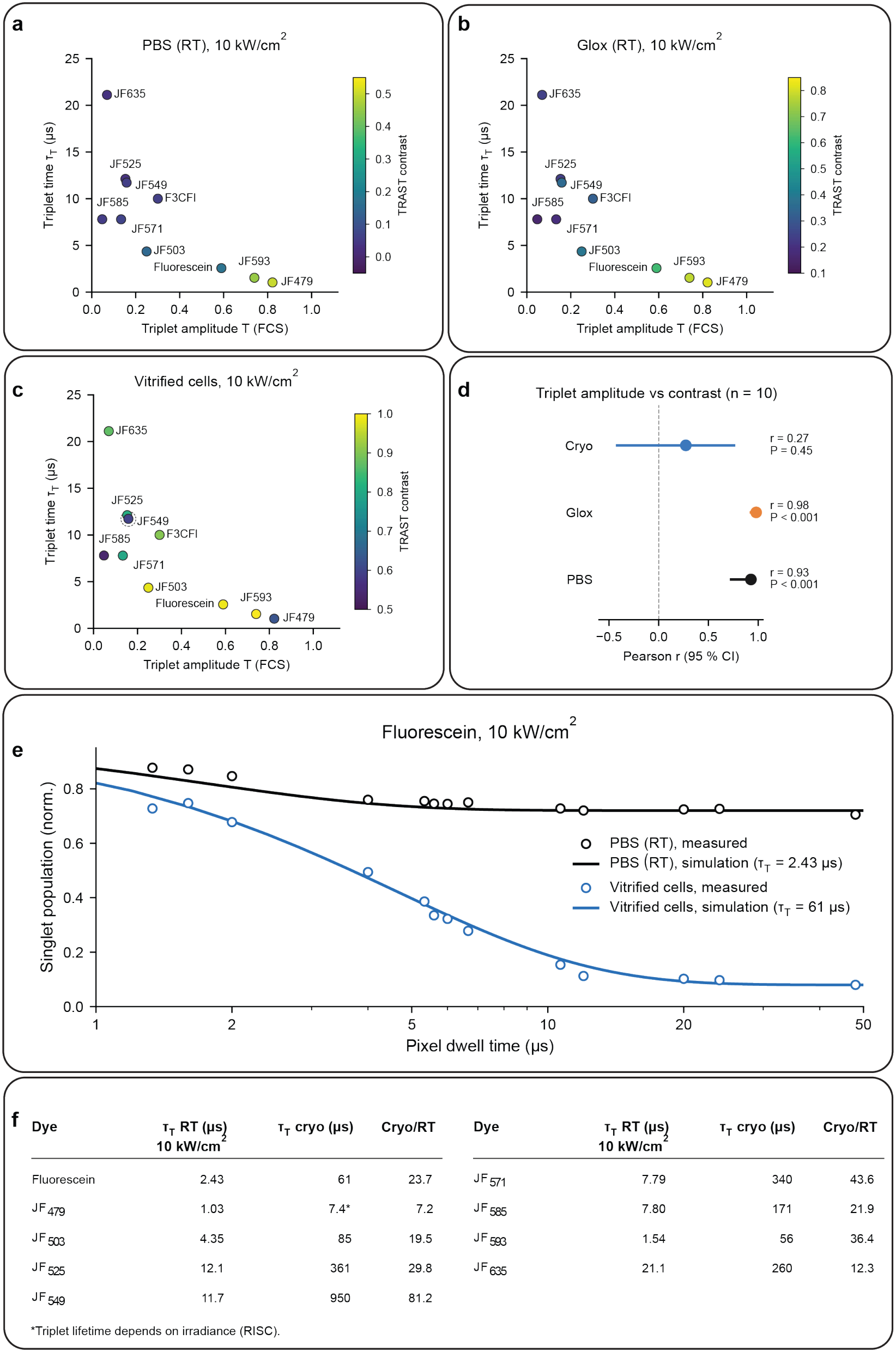
RT triplet parameters correlate with shelving at RT but not in vitrified cells. **a–c**, Triplet lifetime against triplet amplitude from FCS fits in solution (nominal 10 kW/cm², fits from 0.3 µs; Extended Data Fig. 2) for 10 dyes (EF-Red has no FCS fit at 10 kW/cm²). The colour of each point gives the TRAST contrast at 10 kW/cm² in PBS (a), in Glox (b) and in vitrified cells (c). **d**, Pearson correlation between triplet amplitude and TRAST contrast (n = 10 dyes) with 95% confidence intervals (Fisher *z*-transformation). PBS contrasts of fluorescein, F3CFl, JF503 and JF593 end at 50 Hz (1 − *F*_50 Hz_/*F*_1200 Hz_). Vitrified-cell contrasts of JF635 are taken at 10 Hz (1 − *F*_10 Hz_/*F*_1200 Hz_). JF549 in vitrified cells was measured at 514 nm and 10.5 kW/cm² (dashed ring), because no series at 561 nm and 10 kW/cm² is available. **e**, Singlet population of fluorescein at 10 kW/cm² against pixel dwell time in PBS at RT (black) and in vitrified cells (blue); points, measured; lines, three-state model (S0, S1, T1; Methods) with a triplet lifetime of 2.4 µs at RT and 61 µs in vitrified cells (fitted). **f,** Triplet time τ_T_ at RT from FCS of the HaloTag-bound dyes in solution at nominal 10 kW/cm² (fits from 0.3 µs; Methods) and in vitrified cells from model fits of the TRAST data (Methods), with the cryo/RT ratio. *The triplet lifetime of JF479 depends on irradiance (RISC).

For several fluorophores, a prolonged lifetime of the triplet state appears sufficient to account for the observed increase in shelving; for fluorescein, the singlet population measured in vitrified cells can be reproduced by a three-state model in which the measured triplet lifetime increases from 2.57 µs at RT (FCS) to 61 µs (Fig. 4e). For others, however, the experimentally observed TRAST profiles suggest the involvement of additional photophysical processes. This is further supported by the fluorescence decrease in the 400 Hz reference frames of JF525 and JF549, but not of fluorescein and JF571, indicating dark-state populations persisting between consecutive frames (Extended Data Fig. 1d–h). In addition, for dyes with a high triplet yield such as JF479, triplet-state absorption upon vitrification may promote light-induced reverse intersystem crossing (RISC), providing a competing depopulation pathway that limits dark-state accumulation, despite a high propensity for triplet-state formation, consistent with its lower contrast at the highest of three irradiances (Extended Data Fig. 4).

Based on these observations, we can describe three distinct photophysical behaviours in response to vitrification (Extended Data Fig. 1a–c). In type I fluorophores (e.g. JF571), enhanced shelving can primarily be attributed to the prolongation of the lifetime of an existing triplet state. In type II fluorophores (e.g. JF525 and JF549), changes in triplet-state kinetics are accompanied by the potential population of an additional long-lived dark state. In type III fluorophores (e.g. JF479), competing light-induced depopulation pathways, such as RISC, may limit the achievable dark-state population. These distinct responses to vitrification could account for the observed deviations from the relationship between triplet populations and shelving established at RT.

### Other RT photophysical properties do not predict cryogenic shelving

We also asked whether cryogenic shelving could be predicted from other photophysical properties that are known or easily measured for existing fluorophores at RT, which would allow candidate fluorophores for cryo-microscopy to be identified more efficiently. To this end, we characterised the fluorescence lifetimes and the excitation and emission spectra of the fluorophore panel. Literature values of the absorption and emission maxima, extinction coefficients, fluorescence quantum yields and molecular brightness of the dyes, together with the laser lines and detection windows used here, are summarised in Extended Data Table 1.

In vitrified cells, all investigated fluorophores showed a consistent blue shift of 10 to 15 nm in both their excitation and emission spectra (Supplementary Fig. 5). For several dyes such as JF593, JF525 and JF503, vitrification also produced more pronounced vibronic structure, with spectral shoulders becoming distinguishable as secondary excitation or emission peaks. This increased spectral resolution is consistent with reduced thermal broadening and restricted molecular and solvent mobility at cryogenic temperatures, allowing individual vibronic transitions to become more clearly resolved. Despite these changes, neither the spectral properties at RT nor their changes upon vitrification showed an apparent relationship with cryogenic shelving contrast.

We determined fluorescence lifetimes at RT and under cryogenic conditions by fitting fluorescence decay curves using the FLIM analysis module in Leica LAS X. Contrary to our expectation that cooling would consistently prolong fluorescence lifetimes by suppressing non-radiative relaxation pathways, many fluorescence lifetimes either remained unchanged or even decreased upon vitrification (Extended Data Fig. 5c). The decrease was particularly pronounced for JF593, whose fluorescence lifetime decreased from 3.9 ns at RT to 1.8 ns in vitrified cells. However, the extent of these changes did not appear to correlate with cryogenic shelving. While JF479, JF571, JF585 and JF593 all exhibited markedly reduced fluorescence lifetimes upon vitrification, their cryogenic shelving contrasts ranged from 70% for JF585 to above 99% for JF593. Conversely, fluorescein and JF635 exhibited largely unchanged fluorescence lifetimes despite pronounced cryogenic shelving. Neither fluorescence lifetimes at RT nor their changes upon vitrification therefore appeared to be indicative of cryogenic shelving efficiency.

Fast cryo-confocal imaging series of all samples consistently showed an initial drop in fluorescence that stabilised within less than a second (about 0.3 s for fluorescein at 6.5 and 25 kW/cm²) and then remained at a steady-state level, implying a reversible dark state (Supplementary Fig. 6). The implications of this darkstate will be described further in the discussion section.

### Vitrification induces pronounced fluorogenicity in EF-Red

Vitrification altered not only the dark-state shelving behaviour of the investigated dyes but, for some, also their fluorescence brightness. To assess these changes, the same cells (one z-stack each) were imaged at room temperature (RT) and after vitrification using identical laser settings (except for JF585; Methods) and objectives of matched numerical aperture, and the brightness of corresponding z-slices of the RT and cryo stacks was compared (Fig. 5b,c; Extended Data Fig. 5a,b). EF-Red exhibited a pronounced 9.7-fold increase in fluorescence brightness upon vitrification (geometric mean; 95% confidence interval: 8.2 to 11; individual increases of 3.9- to 23-fold, *n = 45 z-slices from 3 cells)*. Representative images acquired at RT and after vitrification are shown in Fig. 5a. JF585 (1.2-fold, n = 48 z-slices from 4 cells), F3CFl (0.95-fold, n = 65 from 5 cells) and JF503 (0.94-fold, n = 94 from 6 cells) showed little change in fluorescence intensity, whereas fluorescein (0.48-fold, n = 34 from 3 cells), JF549 (0.37-fold, n = 47 from 3 cells) and JF635 (0.19-fold, n = 76 from 4 cells) exhibited reduced fluorescence intensities upon vitrification.

**Fig. 5.**
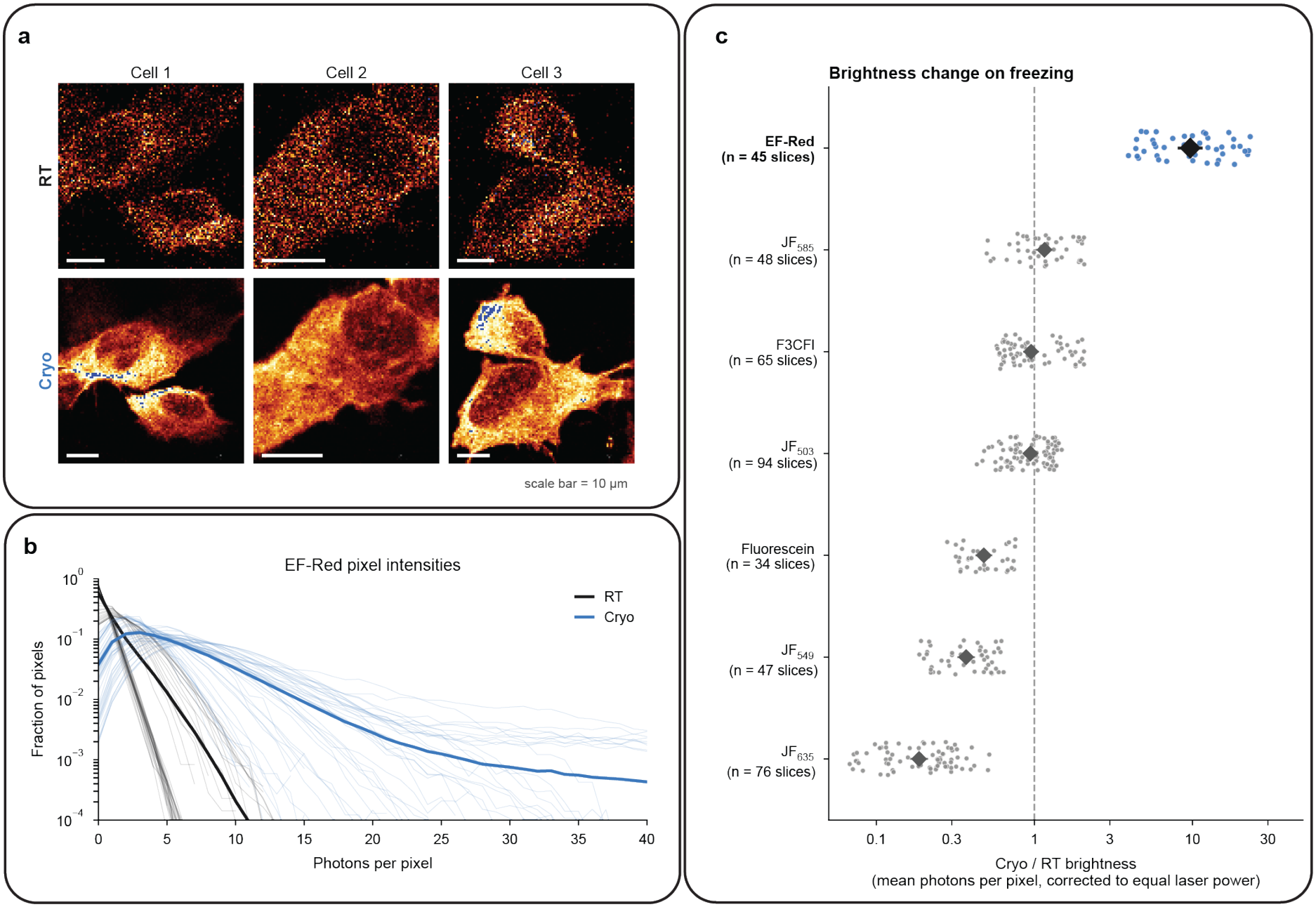
EF-Red becomes bright and shelves strongly in vitrified cells. **a**, Example cells (labelled with EF-Red-HTL) imaged at RT (top) and after vitrification (bottom) with the same laser setting (638 nm); hot colour scale, scale bars 10 µm (the colour scale and field of view differ between RT and cryo images). **b**, Distributions of photon counts per pixel within the mask of EF-Red at RT (black) and in vitrified cells (blue); thin lines, individual z-slices; thick lines, mean. **c**, Ratio of the mean photon count per pixel in vitrified cells to that at RT, per z-slice (points; corresponding z-slices of the RT and cryo stack of the same cell), with the geometric mean (diamonds) and its 95% confidence interval (lines), for EF-Red and the six other dyes of the brightness comparison (number of z-slices in brackets; 3–6 cells per dye). The ratio of JF585 is corrected for the different laser settings.

To assess the contribution of differences in optical performance between the RT and cryogenic imaging configurations, we compared photon counts obtained with the 63× water-immersion objective and the 50× cryogenic objective using a fluorescent reference slide (Thorlabs; Supplementary Fig. 7). While photon counts were largely comparable between the two imaging configurations at shorter excitation wavelengths, excitation at 638 nm resulted in an approximately fourfold reduction in detected photons with the cryogenic imaging configuration. As both JF635 and EF-Red were excited at this wavelength, the apparent decrease in JF635 fluorescence upon vitrification may predominantly reflect differences in optical performance rather than an intrinsic reduction in fluorophore brightness. Conversely, the measured fluorescence enhancement of EF-Red may substantially underestimate the extent of its cryo-fluorogenicity. This pronounced fluorescence enhancement may result from suppressing motion-dependent non-radiative relaxation pathways, including processes associated with twisted intramolecular charge transfer, as molecular mobility becomes restricted within the vitrified matrix.

Changes in fluorescence brightness did not systematically relate to cryogenic shelving contrast, suggesting that the two properties should be considered independently when selecting fluorophores for cryogenic microscopy. Notably, despite its pronounced fluorescence enhancement upon vitrification, EF-Red retained efficient dark-state shelving (95% contrast at 25 kW/cm²; Fig. 2c,d). At a scan frequency of 1200 Hz, its fluorescence intensity exceeded that of the 400 Hz reference by about 40% (Fig. 2a), further highlighting how illumination parameters affect accessible photon yield under cryogenic conditions.

### Dark-state shelving at ice-compatible irradiances as a route to super-resolution cryo-CLEM

For the application of dark-state shelving in cryo-CLEM, the excitation irradiances required to induce pronounced shelving must be compatible with the preservation of vitreous ice for subsequent cryo-ET. To assess this, individual squares of SiO₂-coated gold EM grids were illuminated using complete TRAST acquisition protocols at excitation wavelengths of 488, 514, 561 and 638 nm and irradiances ranging from about 1 to 210 kW/cm². The same grid squares were subsequently examined by cryo-transmission electron microscopy (cryo-TEM; Fig. 6a,b), and devitrification was assessed by the presence of characteristic crystalline ice rings in the power spectra of high-magnification micrographs. No crystalline ice signal was detected at 488, 514 or 561 nm at any irradiance tested (up to 113, 159 and 214 kW/cm², respectively; Fig. 6c–e). At 638 nm, a crystalline ice signal appeared from 65 kW/cm² (Fig. 6f).

**Fig. 6.**
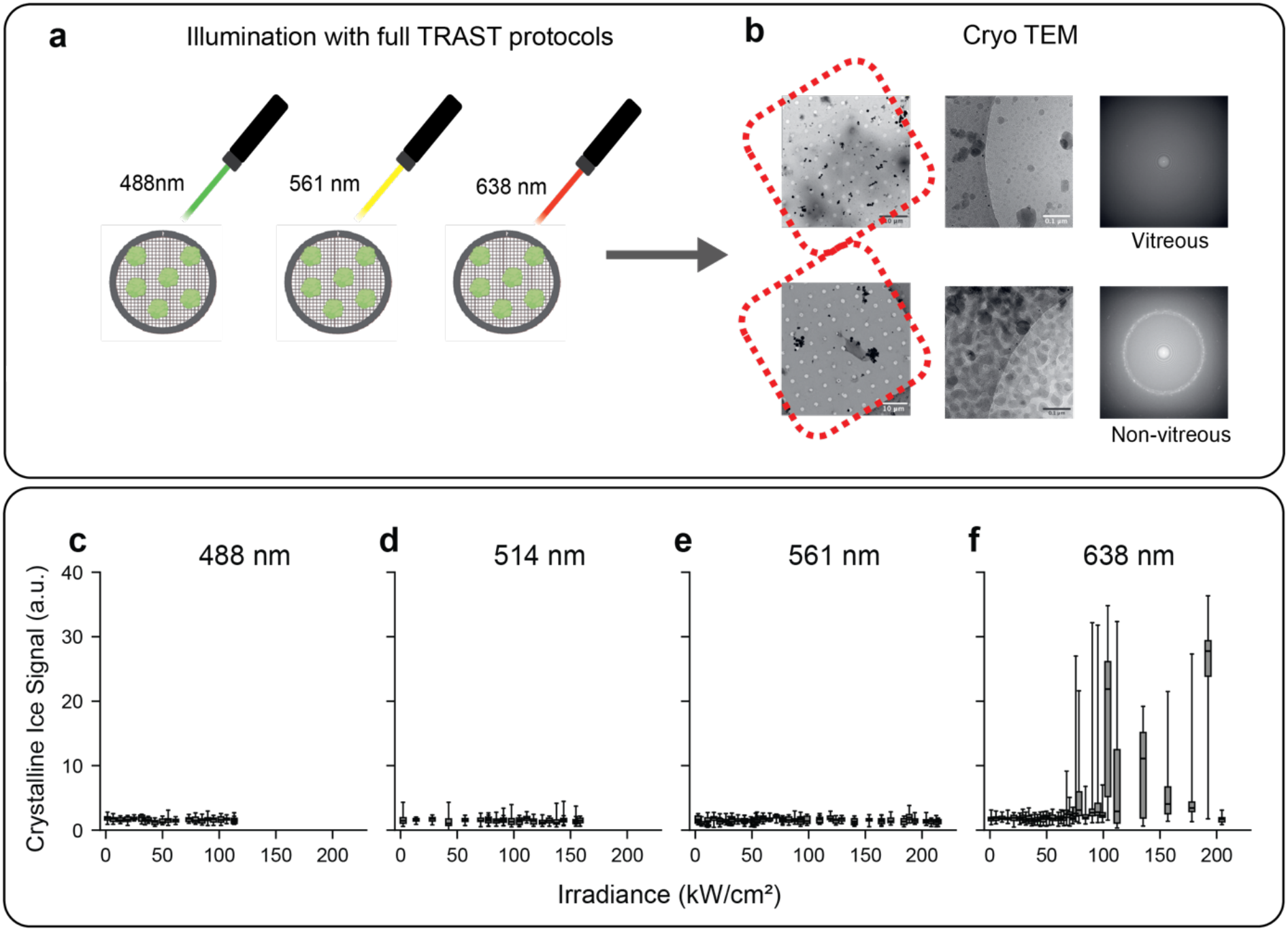
Confocal illumination with the pulsed white-light laser leaves the ice vitreous under shelving conditions. **a**, Individual squares of SiO_2_-coated gold EM grids were illuminated with full TRAST protocols at different wavelengths and irradiances. **b**, Cryo-TEM of illuminated squares: grid-square overviews (scale bar, 10 µm), higher-magnification views (scale bar, 0.1 µm) and the corresponding power spectra. Vitreous ice (top) gives a diffuse pattern and crystalline ice (bottom) distinct rings. **c**–**f**, Crystalline ice signal against irradiance at 488 nm (**c**), 514 nm (**d**), 561 nm (**e**) and 638 nm (**f**). Each box is one illuminated square (centre line, median; box, interquartile range; whiskers, minimum to maximum; *n* = 12–17 (**c**), 20–65 (**d**), 13–33 (**e**) and 13–52 (**f**) micrographs).

The excitation irradiances used to induce pronounced dark-state shelving throughout this study (10 and 25 kW/cm²) therefore fall within the experimentally determined ice-compatible illumination regime. These irradiances considerably exceed previously reported devitrification thresholds for continuous widefield illumination, which are typically below 1 kW/cm² ^11^. This difference is due to the spatially and temporally confined illumination in confocal scanning, where individual sample positions are exposed to high irradiances only for short periods, limiting local energy deposition and heat accumulation^36^.

The pronounced dark-state shelving observed at these irradiances may provide a mechanism for generating spatial fluorescence contrast beyond the diffraction limit under cryogenic conditions. In ground-state depletion and related RESOLFT-type approaches, structured illumination with a central intensity minimum selectively populates non-fluorescent states in the illuminated areas while retaining fluorophores in their excitable ground state in a sub-diffraction-limited region for subsequent read-out^15,16^. The suitability of a fluorophore for this approach depends not only on the achievable shelving contrast but also on the lifetime of the dark-state population for readout and subsequent recovery. Across the dyes shown in Fig. 2, shelving contrasts of at least 87% were achieved at an ice-compatible irradiance of 25 kW/cm² (Fig. 2c,d) with effective dark state lifetimes of tens of microseconds to a millisecond. In imaging regimes based on the pixel dwell times of confocal microscopy, these could be used to improve resolution.

The dye-specific differences in dark-state dynamics described above provide additional criteria for selecting fluorophores for cryogenic super-resolution. Fluorophores that rapidly accumulate in the dark state, such as JF593, may be particularly suitable for efficient shelving during short illumination periods, whereas fluorophores that populate additional long-lived dark states may offer extended fluorescence readout windows due to slower population and de-population kinetics. Importantly, we performed the cryogenic photophysical characterisation presented here on HaloTag-bound fluorophores directly in vitrified cells, accounting for the influence of the local molecular and cellular environment on dark-state behaviour. The experimentally determined shelving contrasts and kinetic parameters are therefore directly relevant to the development of microscopy approaches in biological samples. Unlike cryogenic single-molecule localisation microscopy, which exploits long-lived dark states to temporally separate individual emitters^8^, the proposed approach uses dark-state accumulation as an ensemble property to spatially confine fluorescence emission. Our findings thus provide a photophysical basis for developing dark-state-based super-resolution at liquid-nitrogen temperatures, using established labelling strategies and excitation irradiances compatible with preserving vitreous ice. They also enable the identification of dyes with a lower propensity for dark state formation that can be used for efficient cryo-confocal imaging without significant brightness loss.

## Discussion

The systematic characterisation of a structurally diverse panel of small-molecule fluorophores revealed pronounced dark-state shelving upon vitrification, accessible at confocal excitation irradiances compatible with cryo-CLEM. While structural modifications were associated with distinct shelving behaviours, neither a common structural feature nor a conventional RT photophysical parameter directly predicted cryogenic shelving. These observations highlight that vitrification can alter the balance between competing photophysical pathways in a dye-specific manner.

At RT, the strong correlation between FCS-derived triplet populations and TRAST contrasts, together with the agreement between simulated and experimentally measured TRAST profiles (Extended Data Figs. 3 and 6), supports triplet-state accumulation as a major contributor to the observed shelving^20,21^. The absence of a comparable correlation in vitrified cells indicates that the relationship between RT triplet parameters and dark-state accumulation is not as straightforward upon vitrification. The triplet population at a given irradiance depends on the excitation rate, intersystem crossing yield, and triplet depopulation rates, all of which may be affected differently by vitrification and low temperature.

While the measured cryogenic TRAST profiles clearly show a prolonged residence of the fluorescent molecules in transient dark states compared with RT experiments, the estimates of the effective dark state lifetime based on these measurements are shorter than would be expected from previous research on oxygen-depleted fluorescence^37^. At the same time, rapid repeated imaging of the same samples used for TRAST measurements with identical confocal illumination settings (Supplementary Fig. 6) reveals large and stable dark state populations with lifetimes in the range of hundreds of milliseconds. Instead of detecting separate darkstate populations at different timescales, these two readouts likely represent a single triplet population in the presence and absence of intense illumination and thus reveal the true extent of dark state shelving on confocal microscopes. Previous experiments on cryo-STED^38^ have shown the presence of large and long-lived triplet populations that interfere with STED imaging through RISC pathways. Factoring in even a small triplet absorption cross-section at the excitation wavelength as described for fluorescein^19^ and applying it to a long-lived cryogenic triplet state at the confocal illumination levels used in this study is sufficient to shorten a 150 ms unilluminated triplet lifetime to an effective lifetime of 60 µs under continuous confocal illumination as used in TRAST measurements (Supplementary Fig. 6). Given the clear evidence of even stronger RISC effects for high triplet yield fluorophores like JF479 (Extended Data Fig. 4), it is likely that less pronounced RISC effects are observable for all examined fluorophores and that the long dark states in confocal time-series represent the same triplet population revealed in TRAST measurements. The dependence of the RISC effect on excitation intensity and wavelength adds another layer to the observed decorrelation between dark-state shelving behaviour at cryogenic temperature and measurements at room temperature.

While TRAST provides information about the kinetics of dark-state accumulation and recovery, it does not directly reveal the electronic nature of the underlying states. Based on the observations in this study, three types of photophysical responses to vitrification can be described (Extended Data Fig. 1a–c; Fig. 4f). These can provide a framework for a further investigation of the underlying mechanisms. Type I represents a primarily quantitative change in existing triplet-state dynamics, which may be described by a conventional three-state model with modified kinetic rates even though it likely incorporates RISC transitions as described above. Type II considers the population of an additional dark state, requiring an extension of the photophysical model. Type III considers significant competing dark-state depopulation pathways, which may become particularly relevant for fluorophores with high triplet yields. This classification should be regarded as a working hypothesis rather than a definitive assignment of electronic states. Individual fluorophores may combine characteristics of more than one type, as shown for JF479, which displays both type II and type III characteristics. Further investigations, including excitation-dependent dark-state recovery measurements, transient absorption spectroscopy and phosphorescence characterisation, could help distinguish between these mechanisms and establish more comprehensive kinetic models of fluorophore behaviour under cryogenic conditions.

Cryo-fluorogenicity represents an additional effect of vitrification on dye photophysics. EF-Red, which exhibits very low fluorescence at RT, showed an approximately ten-fold increase in brightness in vitrified cells, whereas bright dyes such as fluorescein, JF549 and JF635 became dimmer. The increase in EF-Red fluorescence may reflect the suppression of motion-dependent non-radiative relaxation pathways upon vitrification, although the underlying mechanism remains to be investigated. This observation expands the potential pool of fluorophores for cryogenic microscopy to include molecules that would otherwise be disregarded based on their low fluorescence at RT. Furthermore, as fluorescence brightness and dark-state shelving do not necessarily change in parallel, both properties should be characterised independently under the conditions in which the fluorophores are intended to be used.

Beyond its potential for super-resolution contrast formation, characterising cryogenic dark-state dynamics has immediate implications for conventional cryogenic fluorescence microscopy. Illumination parameters can be adapted to the photophysical properties of individual fluorophores, using fast scanning to maximise photon yield where shelving is undesirable, or longer dwell times and higher irradiances where dark-state contrast is required. Implementing TRAST on a commercial cryo-confocal microscope enables this characterisation without dedicated spectroscopic instrumentation and with a direct intuitive readout that does not require significant processing. Importantly, the cryogenic measurements presented here were performed directly on HaloTag-bound fluorophores in vitrified cells, accounting for the influence of the local molecular and cellular environment. This makes the extracted photophysical parameters particularly relevant to developing and optimising microscopy approaches in biological samples.

A particularly promising application of these findings is the development of dark-state-based super-resolution microscopy for cryo-CLEM. The combination of pronounced reversible shelving, prolonged dark-state lifetimes, and excitation irradiances compatible with preserving vitreous ice provides a photophysical foundation for spatially selective fluorescence depletion at liquid-nitrogen temperatures. The implementation of such an approach will require further investigation of the relationship between shelving kinetics, dark-state recovery and fluorescence readout, as well as the potential for optically driven recovery to enable repeated shelving cycles. In practical terms, a fluorophore for this approach should (i) shelve efficiently and fully reversibly at irradiances that keep the ice vitreous (here up to 25 kW/cm², whereas crystalline ice appeared only with 638 nm light from 65 kW/cm²; Fig. 6), (ii) accumulate the dark state within short pixel dwell times, (iii) remain in the dark state long enough for readout but return to the ground state, spontaneously or optically, for repeated cycles, and (iv) remain bright after vitrification. Of the dyes screened here, fluorescein, JF503 and JF593 came closest, with contrasts of at least 98% already at 10 kW/cm² (Fig. 2d), and EF-Red combined strong shelving with a large gain in brightness on vitrification (Fig. 5). Remaining steps include measuring the recovery kinetics of the dark states and their optical control, implementing structured depletion on a cryo-confocal microscope and demonstrating sub-diffraction resolution in vitrified cells, and confirming by cryo-ET that such illumination preserves the vitreous ice. Furthermore, the compatibility of spatially structured depletion illumination with preserving vitreous ice remains to be established. The characterisation presented here provides a basis for addressing these questions and for selecting fluorophores according to the specific photophysical requirements of dark-state-based super-resolution. More broadly, our findings highlight the potential of exploiting photophysical properties that emerge upon vitrification, rather than relying exclusively on fluorophore properties established at RT, to develop new imaging modalities for cryo-CLEM.

## Online Methods

### Cell culture and labelling

U2OS cells were cultured in DMEM (Gibco) supplemented with 10% fetal bovine serum, 1% GlutaMAX, 1% non-essential amino acids, 1% pyruvate and CellShield at 37 °C and 5% CO_2_. For the screening, U2OS cells stably expressing a HaloTag-SNAP-NLS fusion protein were generated under hygromycin selection. Brightness measurements (Extended Data Fig. 5a,b) were recorded in COS7 cells stably expressing a TUBB5-HaloTag fusion^39^ (a gift from the Lehmann laboratory, Charité, Berlin), cultured in the same medium under puromycin selection. Dye-HTL conjugates were diluted in DMEM to 1 µM; cells were incubated for 1 h at 37 °C, washed with warm DMEM and incubated for a further 30 min in dye-free medium. For RT imaging, cells were grown in glass-bottom dishes (ibidi) and fixed with 4% paraformaldehyde for 15 min. Measurements in oxygen-depleted buffer used glucose oxidase/catalase (Glox). Dye sources and photophysical properties are listed in Extended Data Table 1.

### Vitrification

Cells were grown on SiO_2_-coated gold R1.2/20 300-mesh grids (Quantifoil), glow-discharged for 30 s in 75/25% Ar/O_2_ (Fischione 1070) and coated with fibronectin for 60 min. After labelling, grids were plunge-frozen in liquid ethane on a Leica EM GP2 (18 °C, 99% relative humidity, 3 s back-side blotting).

### TRAST imaging

RT measurements were performed on Leica Stellaris confocal microscopes (DMI8 stand; HC PL FLUOTAR 50×/0.80 objective) and cryogenic measurements on a Leica Stellaris Cryo confocal microscope (DM6B-Z-CFS stand, HC PL APO 50×/0.90 dry CRYO CLEM objective) at −195 °C, both with a pulsed WLL set to the closest filtered excitation line to the excitation maximum of each dye. Each series alternated 400 Hz reference frames with test frames at 1200, 1000, 800, 600, 200, 100, 50, 10 and 5 Hz. Mean intensities of labelled nuclei were extracted per frame, and each test frame was divided by the mean of the preceding and following 400 Hz frames, per repetition. This sets every 400 Hz frame to 1 (a one-sided reference was used where a neighbour was missing); TRAST curves show these values in acquisition order. For plots against dwell time, only the 400 Hz step between 600 and 200 Hz was kept, and each repetition was normalised to its fastest step (no value was set to zero). Pixel dwell times were calculated from the line frequency and the 128 pixels per line, giving approximately 2.7 µs at 1200 Hz to 640 µs at 5 Hz. Shelving contrast is 1 - *F*_slow_/*F*_fast_, with *F*_fast_ at 1200 Hz (or 1000 Hz) and *F*_slow_ at 5 Hz.

### Fluorescence lifetimes and spectra

Fluorescence lifetimes and excitation and emission spectra were recorded in cells on the same systems. Emission intensities of each 30 nm detection window were assigned to the window centre. Lifetimes were fitted by reconvolution with mono- or bi-exponential models; a bi-exponential model was used only if it lowered χ^2^_red_ by more than 20% with both components above 3% of the intensity. Intensity-weighted mean lifetimes are given as mean ± s.d. over images. Older datasets that could not be decoded outside LAS X are reported as LAS X Fast FLIM values.

### Fluorescence correlation spectroscopy

FCS was measured at RT on a Leica Stellaris 8 STED Falcon at nominal irradiances of 10 and 25 kW/cm². Dyes were diluted to 30 nM in PBS and pre-incubated with purified HaloTag protein. Traces were bleach- and spark-corrected, and autocorrelation curves were fitted from 0.3 µs with a three-dimensional diffusion model with one triplet term, *G*(τ) = *G*(0)[1 − *T* + *T*exp(−τ/τ_T_)](1 + τ/τ_D_)^−1^(1 + τ/(κ^2^τ_D_))^−1/2^, for the triplet amplitude *T* and the triplet time τ_T_.

### Brightness at RT and in vitrified cells

Cells were imaged as confocal *z*-stacks at RT on the Stellaris Cryo microscope (HC APO L U-V-I 63×/0.90 water objective) and, after vitrification, the same cells were relocated on the grid map and imaged again in cryo (HC PL APO 50×/0.90 dry objective), with the same laser line. Counts were scaled to a common pixel dwell time of 1.76 µs. Each stack was segmented by Gaussian smoothing, Otsu thresholding and selection of the largest three-dimensional object; the background (median of pixels far from the mask) was subtracted. The brightness of a z-slice was the mean background-subtracted photon count per pixel within the mask in one z-slice. The RT and cryo stacks of a cell have the same number of z-slices but can differ in scan direction and start position; the slices were therefore paired by choosing the scan direction and an offset of up to four slices that maximised the correlation of the slice-wise mean-intensity profiles of the two stacks, and corresponding slices were paired. Slices with 50 or fewer mask pixels or a non-positive mean were excluded. The change on vitrification was the ratio of the cryo to the RT value for the same pair of z-slices. For JF585, each value was divided by its irradiance (Methods, Irradiance calibration), assuming fluorescence is linear in irradiance. Ratios are summarised as geometric means with 95% confidence intervals from the *t*-distribution of the log ratios of all z-slices. Because slices of the same stack are not independent, these intervals describe the variation between z-slices and underestimate the uncertainty between cells. To check that the two objectives give comparable signal, we imaged a fluorescent test slide (Thorlabs) with both objectives at RT at the same laser settings (100 frames each; Supplementary Fig. 7). Relative to the RT objective, the mean counts with the cryo objective were 1.07-, 1.01-, 0.79- and 0.27-fold at 488, 514, 561 and 638 nm, respectively (HyD S 3 detector; 638 nm, 1.38 versus 5.01 counts per pixel).

### Triplet parameters from TRAST

Due to the TRAST measurement procedure of progressively increasing illumination times, every datapoint contains the information of all previous datapoints and does not directly represent the dark state equilibration of the fluorophores. The direct representation of the fluorophore singlet population under illumination can be derived from TRAST data by:

- Multiplying the normalized intensity values in the TRAST dataset with their pixel dwell times to obtain the total collected signal for each datapoint
- Subtracting previous datapoints from the subsequent ones and renormalizing to the difference between their pixel dwell times

Since the TRAST measurement time window may not fully cover the dark state equilibration curve, these values can then be fitted with a single exponential fit with offset (*y_t_* = *ae*^−*bt*^ + *c*) to determine the starting intensity of the measurement (*a* + *c*) and the steady state equilibration (*c*).

By calculating the excitation rate *k_exc_* from the photon number (intensity/photon energy) and the fluorophore excitation cross-section *σ_exc_* and multiplying it with the RT triplet yield *Q_isc_* obtained from the FCS measurements, the intersystem crossing rate *k_isc_* can be estimated as *k_exc_* × *Q_isc_*.

At steady state 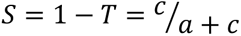, the triplet return rate equals the now known triplet generation rate *k_isc_* and this information was used to estimate the triplet lifetime. Since the triplet generation rate constant *k_isc_* of the experiment is illumination-dependent and triplet return rate *k_T_* is only dependent on the molecular properties separate (illuminated) pixel and (unilluminated) frame times (*t_p_* and *t_F_*)were used for the estimate. It was then assumed that:

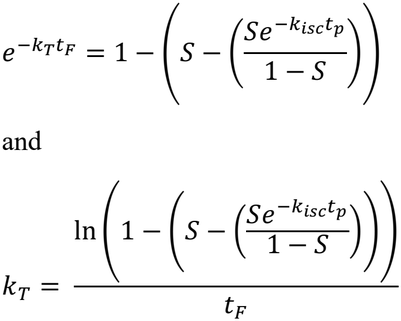

For the continuous illumination in TRAST measurements *t_F_*was set equal to *t_p_*. Using these estimated parameters fluorescence decay curves in TRAST measurements as well as in confocal time series could be numerically simulated with the following function:

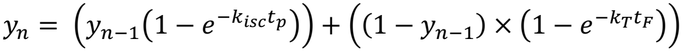

### Fast confocal time series

Time series of 3000 frames (256 × 128 pixels, 0.11 µm pixels) were recorded in vitrified cells expressing LifeAct-HaloTag and labelled with fluorescein-diacetate-HTL, using the resonant scanner of the cryo-confocal microscope (8000 Hz, bidirectional, 148 ns pixel dwell, 11.9 ms per frame) at 488 nm and 6.5 or 25 kW/cm². We normalised the mean intensity within an Otsu mask of the first 20 frames, minus the background (mean of the darkest 20% of pixels), to the first frame. For the simulation (Supplementary Fig. 6c,d), each frame was treated as a single exposure of effective duration texp = π(FWHM/2)²/(vΔy) = 0.75 µs, with FWHM = 0.51λ/NA, scan speed v and line spacing Δy, during which a bright molecule is shelved with probability 1 − exp(−k01ΦISCtexp) (k01 as above, scaled to the irradiance; ΦISC = 0.032), followed by return of shelved molecules to the ground state with the triplet lifetime until the next frame.

### Cryo-electron microscopy

Au 300-mesh grids with a holey SiO_2_ foil (R2/2, Quantifoil) were incubated with mouse heavy-chain apoferritin (3.2 mg ml^−1^ in 20 mM HEPES pH 7.5, 80 mM NaCl, 1.7 mM DTT) and plunge-frozen as above. After low-magnification mapping on a Glacios TEM (Thermo Fisher Scientific, 200 kV, Selectris X energy filter, Falcon 4i detector, SerialEM^40^), grids were transferred to the Stellaris Cryo, and individual grid squares were illuminated with TRAST protocols at increasing irradiance. The grids were then returned to the Glacios, and high-magnification micrographs (EFTEM, 100,000× nominal magnification, 1.1425 Å pixel size, 50 µm C2 aperture, 40 e^−^ Å^−2^, 6.1 s exposure, 10 eV slit) were acquired on all illuminated squares. Micrographs and their corresponding power spectra were initially assessed visually for signs of devitrification; crystalline ice was seen only on squares illuminated at 638 nm with 65 kW/cm² or more. The presence of crystalline ice rings in the power spectra was quantified in RELION 5^41^ using rlnCtfIceRingDensity, which corresponds to the summed magnitude of the background-subtracted, rotationally averaged power spectrum between 0.25 and 0.28 Å⁻¹, the frequency range of the main crystalline ice reflections.

### Use of large language models

Claude (Anthropic) was used to assist with data-analysis scripts (extraction and normalisation of TRAST series, model fitting) and with editing the manuscript text. All analyses and text were checked by the authors, who take full responsibility for the content.

## Data availability

The data supporting the findings of this study are available from the corresponding author upon reasonable request.

## Code availability

The custom code used for TRAST data normalisation and analysis and for the three-state simulations is available from the corresponding author upon reasonable request.

## Acknowledgements

This work was funded by the European Union’s Horizon Europe project IMAGINE (GA #101094250). We thank B. Ugarte-Uribe for support with cell biology and the members of the Zimmermann and Mattei teams. P.S.K. and J.H. are supported by the Add-On Fellowship for Interdisciplinary Life Sciences of the Joachim Herz Foundation. E.Py. is funded by the Deutsche Forschungsgemeinschaft (DFG) – SPP2416, project number 525894472, and the EMBL Interdisciplinary Postdoc Programme (EIPOD). We acknowledge the services of the EMBL Imaging Centre, supported by the Boehringer Ingelheim Foundation. We thank Leica Microsystems for providing access to their confocal microscopes used in this study.

## Author contributions

P.S.K., A.C.B.R. and T.Z. conceived the study. P.S.K. performed the TRAST, lifetime and spectral measurements and analysed the data. A.C.B.R. performed FCS measurements and dye characterisation. J.G. prepared samples for and performed TRAST measurements. C.D. provided dyes and selected the panel. S.F. contributed to cryo-EM acquisition. E. Pe. performed analysis of the FCS measurements. E.Py. performed cryo-EM data analysis. J.H. wrote data analysis scripts. T.Z. developed the fluorophore simulator and supervised the work. P.S.K. wrote the manuscript with input from all authors.

## Extended Data

**Extended Data Fig. 1.**
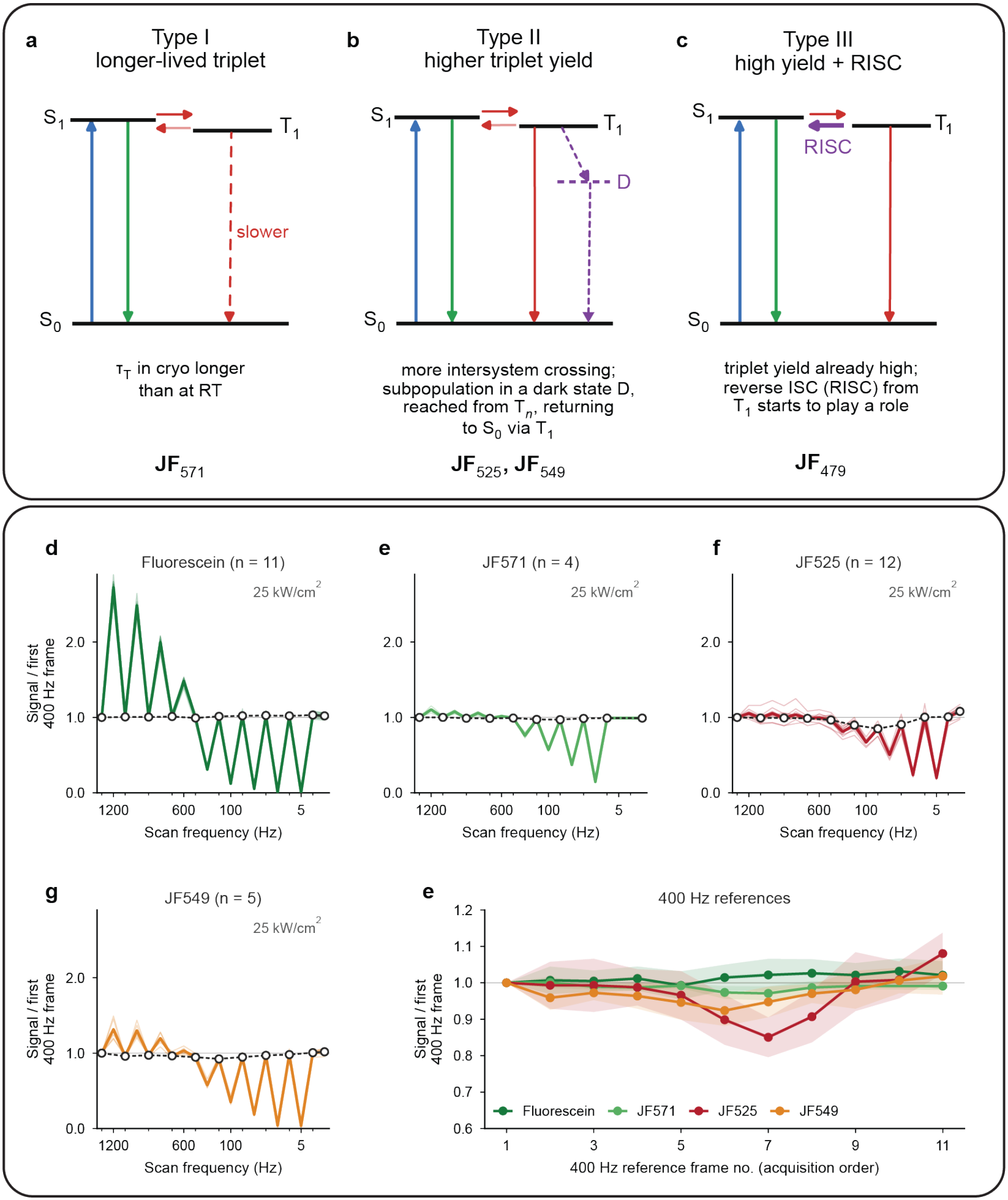
Types of dark-state response to vitrification and 400 Hz reference frames in vitrified cells. **a–c**, Scheme of the three proposed types of response: **Type I (a), longer-lived triplet (JF571):** the triplet state is the same, but its lifetime (τ_T_) is extended in amorphous ice, so its decay to the ground state is slower (dashed arrow). **Type II (b), higher triplet yield (JF525, JF549):** intersystem crossing into T_n_ is more efficient (thick arrow); a subpopulation may populate a different kind of dark state (D) from T_n_ that is not observable at RT and returns to S_0_ via T_1_ (dashed). **Type III (c), high triplet yield and RISC (JF479):** the triplet yield is already high, and reverse intersystem crossing (RISC) from the triplet state back to S_1_ starts to play a role. d–h, 400 Hz reference frames in vitrified cells at 25 kW/cm² (the series of Figs. 2 and 3). d–g, TRAST series before normalisation: every frame is divided by the first 400 Hz frame of its repetition; open circles, mean of the 400 Hz reference frames; thin lines, repetitions; thick lines, mean. The references stay close to their first value for fluorescein (d; n = 11; lowest reference 0.99 ± 0.04) and JF571 (e; n = 4; 0.96 ± 0.02; lowest scan frequency 10 Hz), but fall after the 200 and 100 Hz steps for JF525 (f; n = 12; 0.85 ± 0.05) and JF549 (g; n = 5; 0.90 ± 0.03) and recover by the end of the series (last reference 1.08 ± 0.06 and 1.02 ± 0.05; mean ± s.d. per repetition). h, Mean ± s.d. of the 400 Hz reference frames in acquisition order.

**Extended Data Fig. 2.**
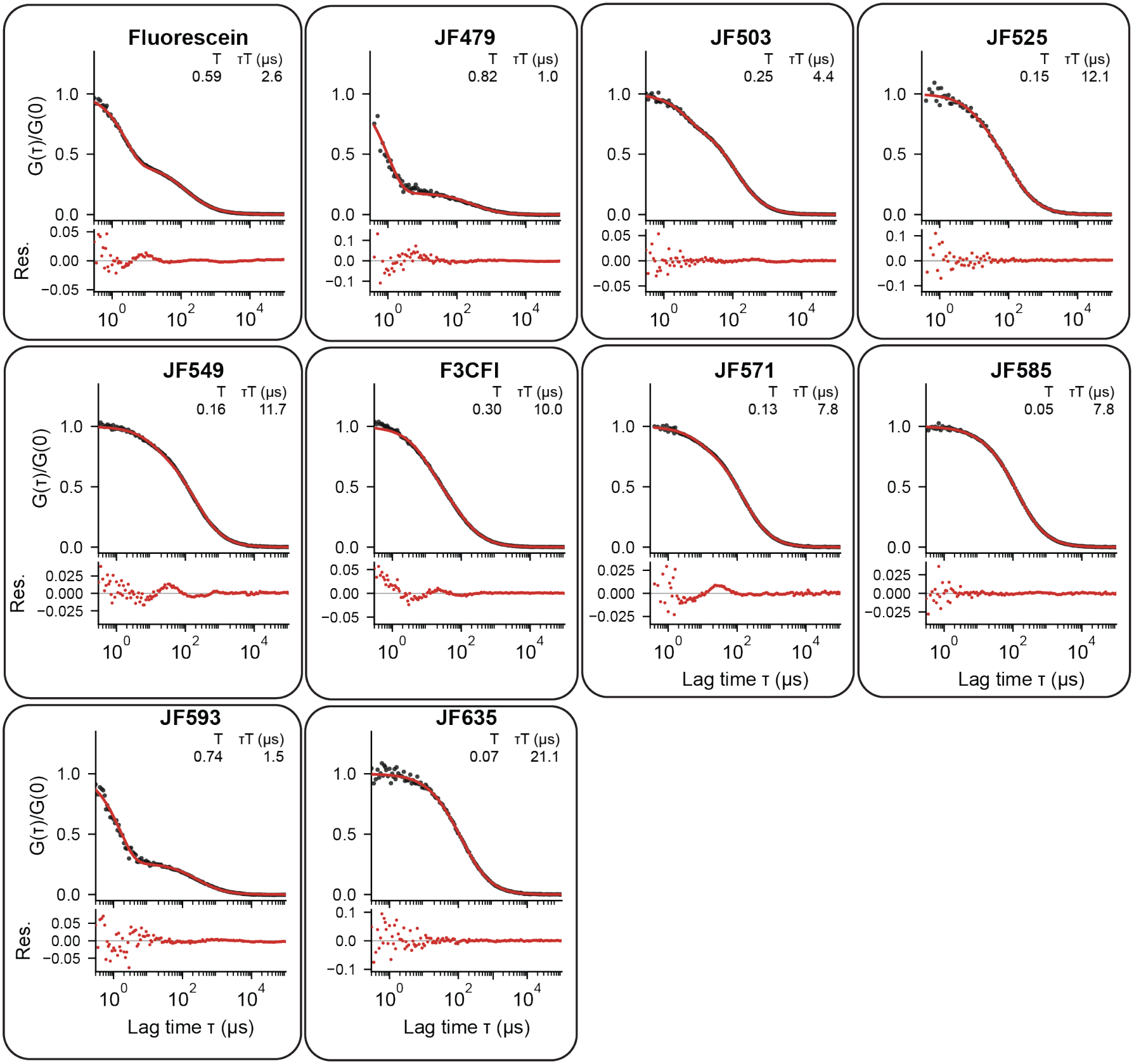
FCS of HaloTag-bound dyes. Bleach- and spark-corrected autocorrelation curves (black) with fits from 0.3 µs (red) and residuals, at nominal 10 kW/cm², measured in PBS at RT with purified HaloTag protein; the fitted triplet amplitude T and triplet lifetime τT are given in each panel and used in Fig. 4 (EF-Red has no fit at 10 kW/cm²). The triplet amplitudes at 25 kW/cm² shown in Fig. 3 were obtained in the same way (example curves at 25 kW/cm² in Supplementary Fig. 4).

**Extended Data Fig. 3.**
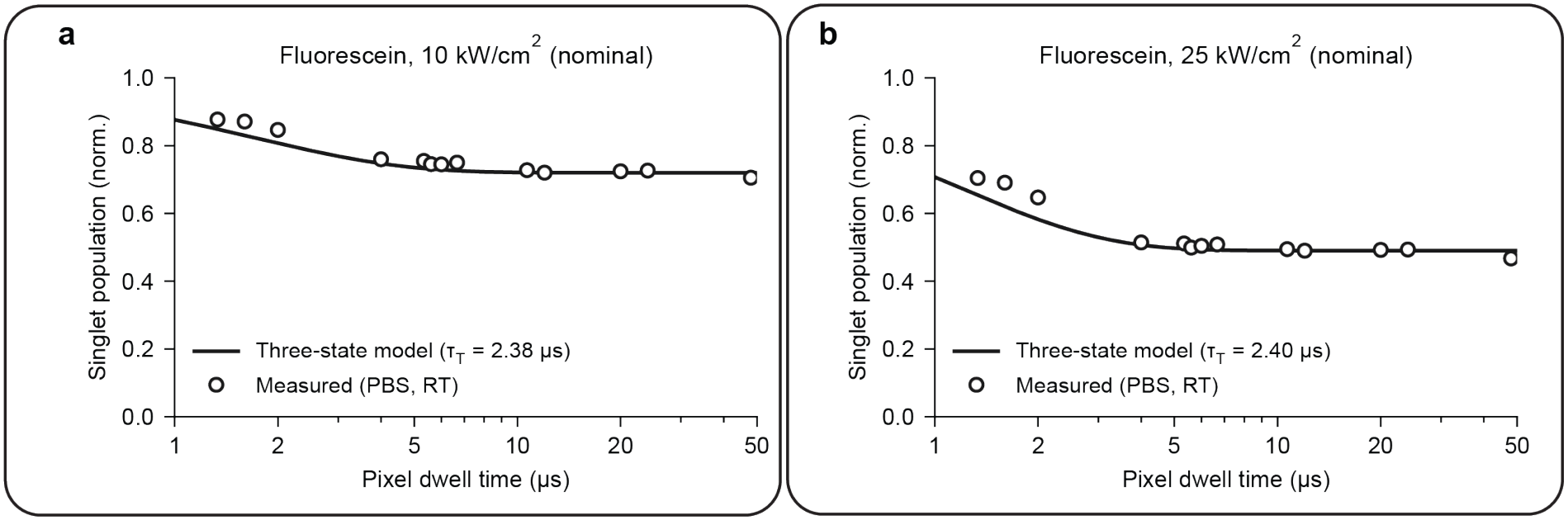
Three-state model of the fluorescein TRAST data at RT. Singlet population of fluorescein in PBS at RT (points, from the TRAST data) against pixel dwell time at nominal 10 kW/cm² (a) and 25 kW/cm² (b), with the three-state model (S0, S1, T1; Methods; lines) using a fluorescence lifetime of 4.65 ns and an intersystem-crossing yield of 0.032, excitation rates of 5.1 × 10⁶ s⁻¹ (a) and 1.4 × 10⁷ s⁻¹ (b), and fitted triplet lifetimes of 2.38 µs (a) and 2.40 µs (b), close to the FCS value (2.6 µs; Extended Data Fig. 2).

**Extended Data Fig. 4.**
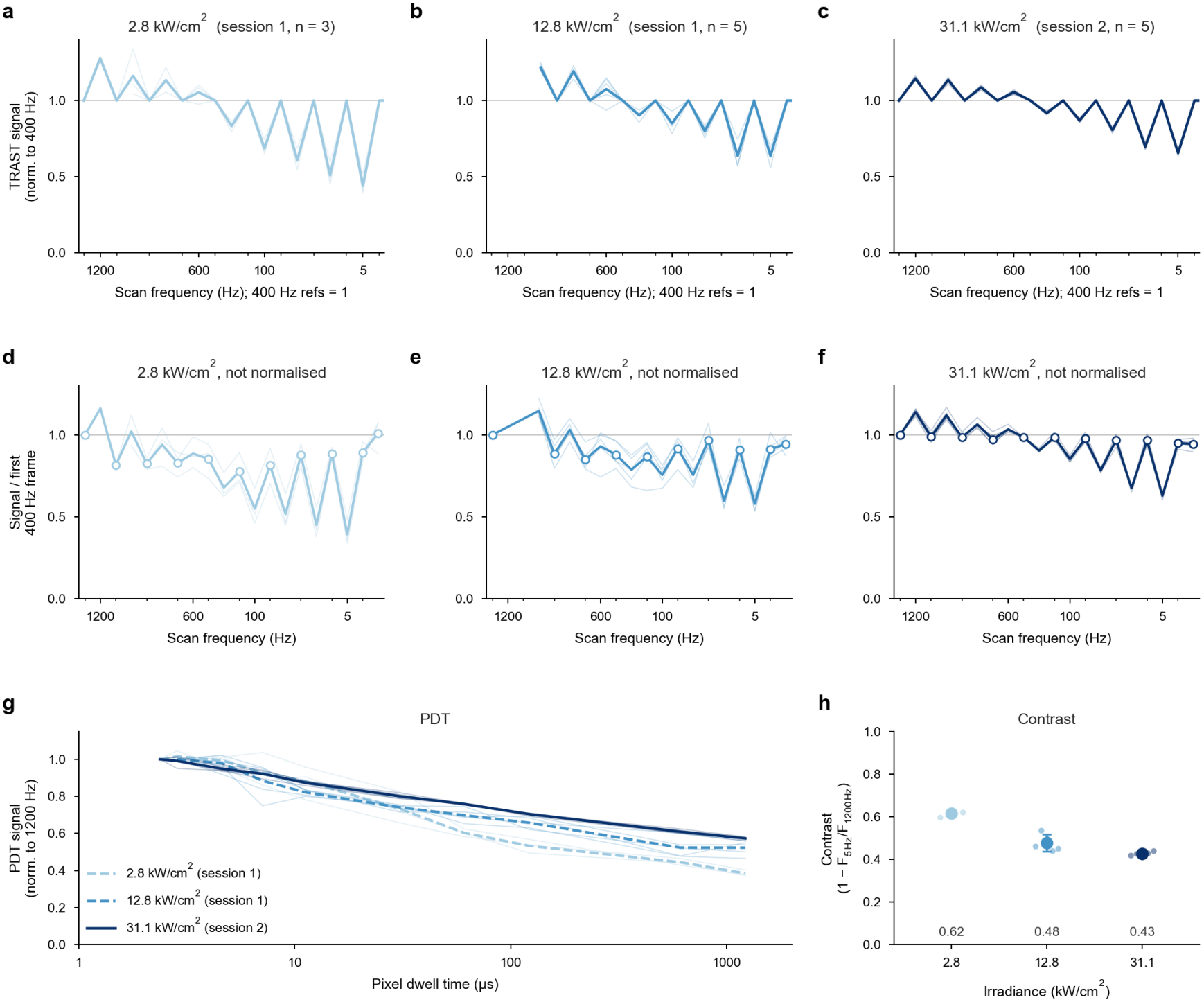
Irradiance dependence of JF479 shelving in cryo. **a–c**, TRAST curves of JF479 in vitrified cells at 2.8 (a), 12.8 (b) and 31.1 kW/cm² (c), excitation at 488 nm, normalised to the 400 Hz reference frames. 2.8 and 12.8 kW/cm² were recorded in one session with identical settings (3 and 5 series), 31.1 kW/cm² in a second session (5 series); mean intensity of a hand-drawn region around the labelled cell. **d–f**, The same series without 400 Hz normalisation (every frame divided by the first 400 Hz frame of its series; circles, 400 Hz reference frames), as in Extended Data Fig. 1d–g. The 400 Hz references decrease during the series and recover in the final, delayed reference, most strongly at the lowest irradiance (largest decrease 22%, 15% and 5% at 2.8, 12.8 and 31.1 kW/cm²). **g**, Fluorescence against pixel dwell time, each series normalised to its 1200 Hz value (1000 Hz for series without a 1200 Hz step); dashed lines, session 1; solid line, session 2. **h**, Contrast, 1 − F(5 Hz)/F(1200 Hz) (F(1000 Hz) for series without a 1200 Hz step), per series (points) and mean ± s.d.: 0.62 ± 0.02, 0.48 ± 0.04 and 0.43 ± 0.01. Thin lines, individual series; thick lines, mean.

**Extended Data Fig. 5.**
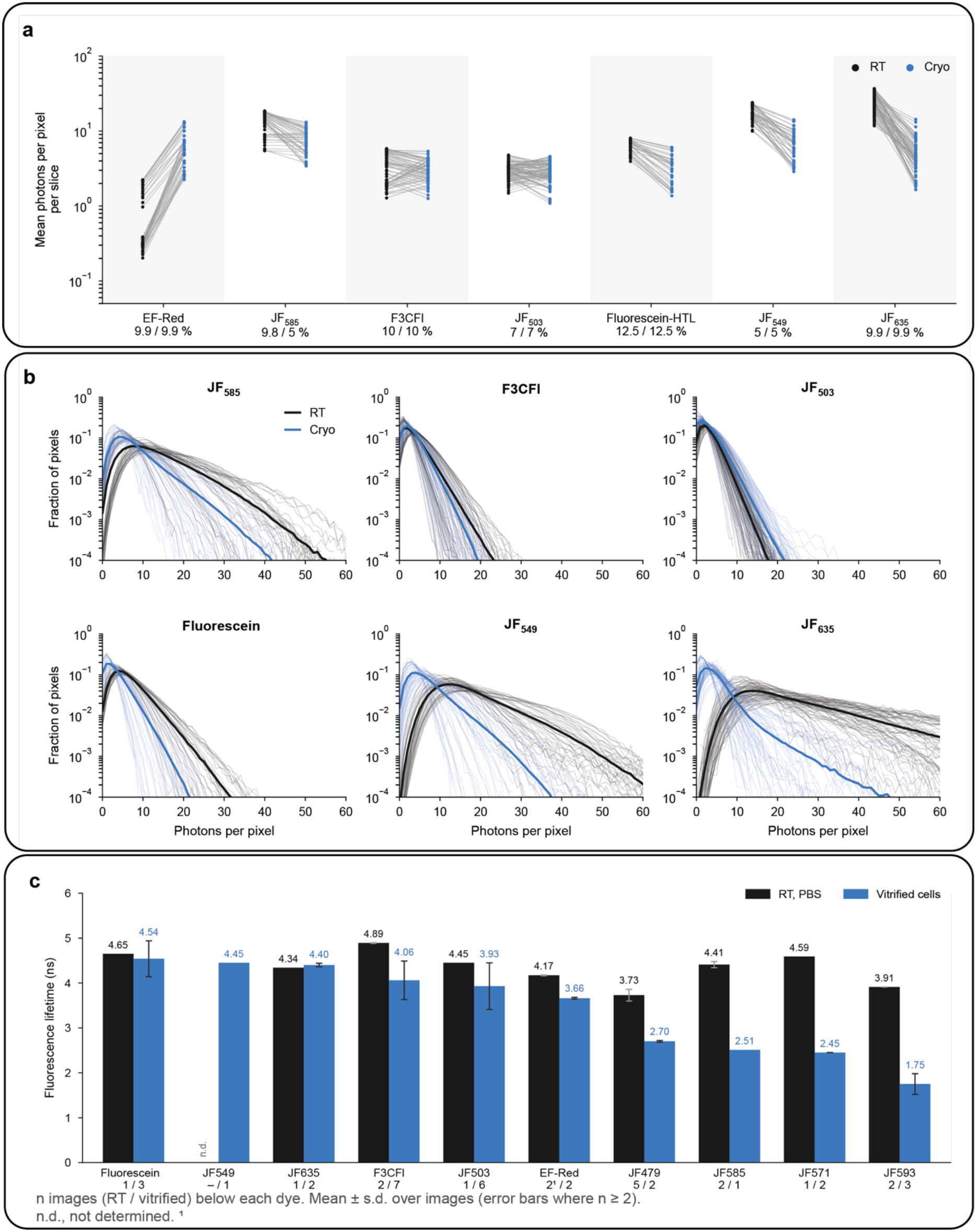
Change in brightness and fluorescence lifetime on vitrification. The same cells (one z-stack each) were imaged at RT and after vitrification, and corresponding z-slices of the two stacks were paired (Methods). **a**, Mean background-subtracted photon count per pixel of every z-slice at RT (black) and after vitrification (blue) for the seven dyes of the brightness comparison; lines connect the same z-slice. The laser setting at RT / in cryo (%) is given below each dye. JF585 was imaged at different laser settings (9.8% at RT, 5.0% in cryo), so its ratio in Fig. 5c is corrected for irradiance assuming fluorescence is linear in irradiance. **b**, Distributions of photon counts per pixel within the masks of the six dyes other than EF-Red (the distributions of EF-Red are shown in Fig. 5b); thin lines, individual z-slices; thick lines, mean distribution. Black, RT; blue, vitrified. **c**, Intensity-weighted mean fluorescence lifetime of the dyes of Fig. 2d with a measured lifetime, in PBS at RT (black) and in vitrified cells (blue), ordered by the lifetime in vitrified cells (mean ± s.d. over images; number of images below each dye, RT / vitrified cells). Lifetimes were fitted by reconvolution in cells (Methods). ^1^LAS X Fast FLIM value (no fit). n.d., not determined. JF525 was not measured.

**Extended Data Fig. 6.**
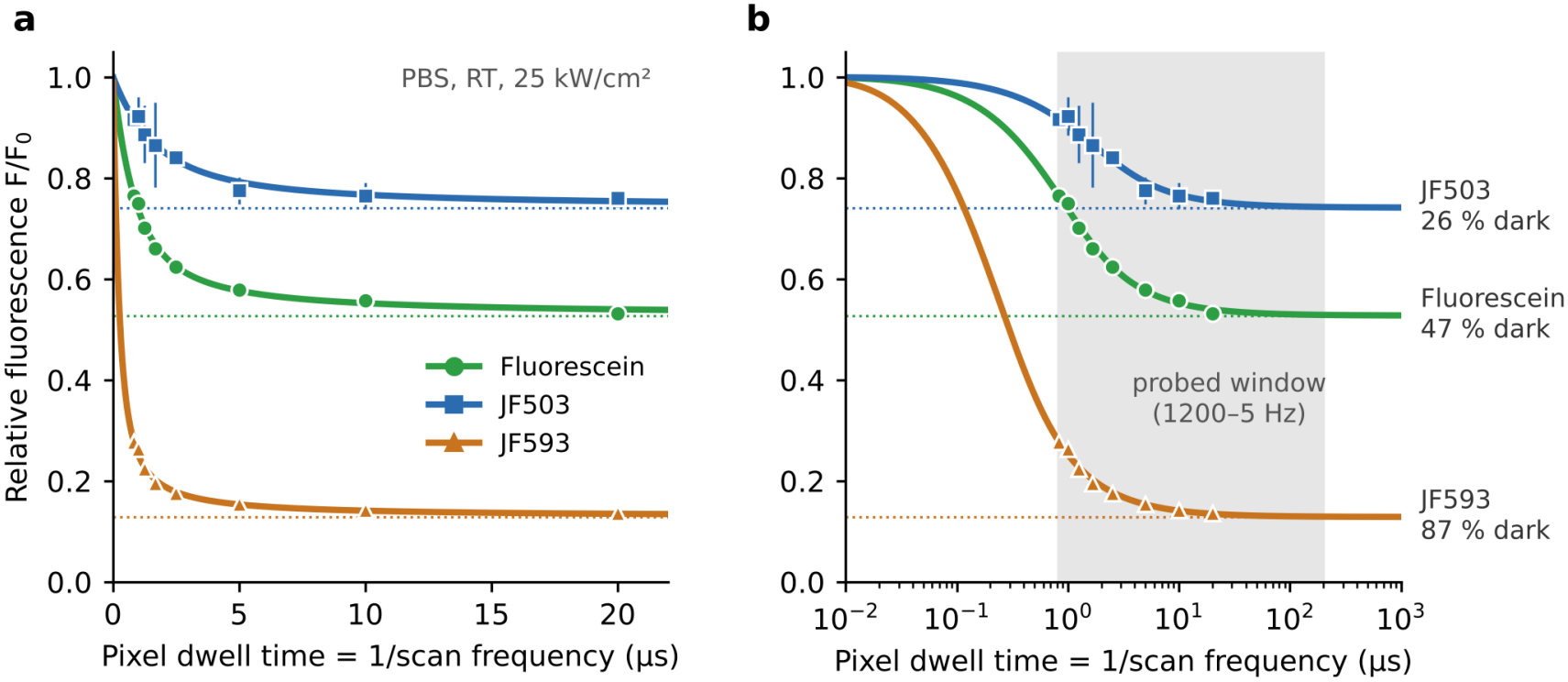
Shelving curves of three dyes in PBS relative to the probed dwell-time window. TRAST data of fluorescein, JF503 and JF593 in PBS at RT and nominal 25 kW/cm² (points, mean ± s.d. of 5-7 series acquired from 1200 to 50 Hz, normalised to the model at 1200 Hz) with fits of a three-state model (lines; S_0_, S_1_, T_1_; Methods). Intersystem-crossing and triplet-decay rates were fitted jointly to the data at nominal 10 and 25 kW/cm²; excitation cross-sections were taken from the simulator, fluorescence lifetimes from Fig. 2d, and the dwell time was taken as 1/*f*. Fluorescence is given relative to its value without dark-state population (*F*/*F*_0_); dotted lines and labels give the steady-state dark-state population. **a**, Linear dwell-time axis. **b**, Logarithmic axis; grey, dwell times probed between 1200 and 5 Hz.

**Extended Data Table 1.** Photophysical properties of the dyes and the excitation and detection settings used. Absorption (λ_abs_) and emission (λ_em_) maxima, molar extinction coefficients (ε), fluorescence quantum yields (Φ) and molecular brightness (ε × Φ) of the free dyes from the literature (references next to the dye names), ordered by absorption maximum, and the laser line (λ_exc_) and detection window used for TRAST in vitrified cells (cryo) and at RT (PBS and Glox) in this study. Detection windows are given as set on the detector, rounded to 1 nm.

| **Dye** | λ<sub>abs</sub> (nm) | λ<sub>em</sub> (nm) | ε (M<sup>−1</sup> cm<sup>−1</sup>) | Φ | ε × Φ (M<sup>−1</sup> cm<sup>−1</sup>) | λ<sub>exc</sub> (nm) | Detection (nm) |
|---|---|---|---|---|---|---|---|
| JF479<sup>26</sup> | 470 | 517 | 48,000 | 0.62 | 29,760 | 488 | 498–598 |
| Fluorescein<sup>42,43</sup> | 494<sup>a</sup> | 521<sup>a</sup> | 76,900 | 0.93 | 71,517 | 488 | 498–598 |
| JF503<sup>25</sup> | 503 | 529 | 90,000 | 0.87 | 78,300 | 488 | 498–598 |
| F3Rh110<sup>27</sup> | 516 | 536 | 84,500 | 0.84 | 70,980 | 488 | 500–600 |
| JF525<sup>25</sup> | 525 | 549 | 122,000 | 0.91 | 111,020 | 514 | 524–624 |
| JF549<sup>24</sup> | 549 | 571 | 101,000 | 0.88 | 88,880 | 561 | 571–671 |
| JF552<sup>28</sup> | 552 | 575 | 100,000 | 0.83 | 83,000 | 561 | 572–688 |
| F3CFl<sup>27</sup> | 564 | 585 | 97,000 | 0.54 | 52,380 | 561 | 571–721 |
| JF571<sup>26</sup> | 571 | 590 | 101,000 | 0.78 | 78,780 | 561 | 571–721 |
| F3CRh110<sup>27</sup> | 575 | 597 | 98,400 | 0.53 | 52,152 | 561 | 571–671 |
| JF585<sup>25</sup> | 585 | 609 | 100,000 | 0.78 | 78,000 | 561 | 571–671 |
| JF593<sup>26</sup> | 593 | 612 | 90,000 | 0.55 | 49,500 | 561 | 571–671 |
| F3SiFl<sup>27</sup> | 598 | 614 | 84,000 | 0.50 | 42,000 | 561 | 570–654 |
| JF630<sup>30</sup> | 639 | 656 | 32,000 | 0.70 | 22,400 | 561 | 570–650 |
| JF635<sup>25</sup> | 640 | 656 | 81,000 | 0.75 | 60,750 | 638 | 648–748 |
| EF-Red<sup>29</sup> | 654 | 679 | 70,000 | 0.01 | 700 | 638 | 648–748 |
| JF669<sup>26</sup> | 669 | 682 | 112,000 | 0.37 | 41,440 | 638 | 650–753 |
| JF690<sup>26</sup> | 690 | 707 | 150,000 | 0.24 | 36,000 | 638 | 648–732 |

**Extended Data Table 2.** Shelving of further dyes of the screening panel. Contrast of seven further HaloTag-ligand dyes in vitrified cells (cryo) and at RT in PBS and in oxygen-depleted buffer (Glox), ordered by absorption maximum (structures in Supplementary Fig. 1b). These dyes were measured at two lower, uncalibrated laser settings (F3Rh110, JF552, F3CRh110, JF669) or once with a continuous-wave laser (F3SiFl, JF630, JF690), not at the calibrated 10 and 25 kW/cm² of Fig. 2. F3Rh110 and F3SiFl were not measured in Glox, JF630 not at RT. n, repetitions.

| **Dye** | Condition | λexc (nm) | Laser (%) | Irradiance (kW/cm²)<sup>a</sup> | n | Contrast (%)<sup>b</sup> | Reference (Hz)<sup>c</sup> |
|---|---|---|---|---|---|---|---|
| F3Rh110 | Cryo | 488 | 10.0 | 13 | 2 | 69 ± 1 | 1200 |
|  | Cryo | 488 | 19.0 | 24 | 2 | 72 ± 12 | 1000 |
|  | PBS (RT) | 488 | 5.5 | 7 | 3 | 5 ± 2 | 1000 |
|  | PBS (RT) | 488 | 11.0 | 14 | 3 | 2 ± 3 | 1000 |
| JF552 | Cryo | 561 | 2.5 | 6 | 2 | 16 ± 7 | 1200 |
|  | Cryo | 561 | 4.9 | 12 | 3 | 21 ± 2 | 1200 |
|  | PBS (RT) | 561 | 2.5 | 6 | 3 | 1 ± 1 | 1200 |
|  | PBS (RT) | 561 | 4.9 | 12 | 3 | 1 ± 1 | 1200 |
|  | Glox (RT) | 561 | 2.5 | 6 | 3 | 36 ± 3 | 1200 |
|  | Glox (RT) | 561 | 4.9 | 12 | 3 | 57 ± 0 | 1200 |
| F3CRh110 | Cryo | 561 | 2.5 | 6 | 3 | 24 ± 4 | 1200 |
|  | Cryo | 561 | 4.9 | 12 | 3 | 36 ± 2 | 1200 |
|  | PBS (RT) | 561 | 2.5 | 6 | 3 | −1 ± 8 | 1200 |
|  | PBS (RT) | 561 | 4.9 | 12 | 3 | 1 ± 2 | 1200 |
|  | Glox (RT) | 561 | 2.5 | 6 | 3 | 15 ± 5 | 1200 |
|  | Glox (RT) | 561 | 4.9 | 12 | 3 | 20 ± 2 | 1200 |
| F3SiFl | Cryo | 561 | 5.1 | CW<sup>d</sup> | 6 | 77 ± 8 | 1000 |
|  | PBS (RT) | 561 | 5.0 | CW<sup>d</sup> | 6 | 5 ± 16 | 1000 |
| JF630 | Cryo | 561 | 1.9 | CW<sup>d</sup> | 4 | 47 ± 5 | 1000 |
| JF669 | Cryo | 638 | 3.5 | 8 | 4 | 22 ± 1 | 1200 |
|  | Cryo | 638 | 4.9 | 11 | 4 | 69 ± 29 | 1200 |
|  | PBS (RT) | 638 | 2.5 | 6 | 3 | 3 ± 6 | 1200 |
|  | PBS (RT) | 638 | 4.9 | 11 | 3 | 0 ± 1 | 1200 |
|  | Glox (RT) | 638 | 2.5 | 6 | 3 | 17 ± 9 | 1200 |
|  | Glox (RT) | 638 | 4.9 | 11 | 3 | 14 ± 3 | 1200 |
| JF690 | Cryo | 638 | 0.4 | CW<sup>d</sup> | 4 | 33 ± 5 | 1000 |
|  | PBS (RT) | 638 | 1.5 | CW<sup>d</sup> | 3 | 4 ± 1 | 1000 |
|  | Glox (RT) | 638 | 1.5 | CW<sup>d</sup> | 3 | 50 ± 1 | 1000 |

<sup>a</sup> Estimated from the laser setting with the irradiance calibration of the cryo microscope; RT values are not independently calibrated. <sup>b</sup> 1 − F(5 Hz)/F(reference), mean ± s.d. over repetitions; fluorescence of the pixels above an Otsu intensity threshold. <sup>c</sup> 1000 Hz for series without a 1200 Hz step. <sup>d</sup> Continuous-wave laser; irradiance not calibrated (laser setting given).

