## Supplementary Information for "Analysis of small-molecule dyes reveals exploitable dark states in cryo-fluorescence imaging"

*Corresponding author. E-mail: timo.zimmermann@embl.de*


*Reference numbers refer to the reference list of the main text.*

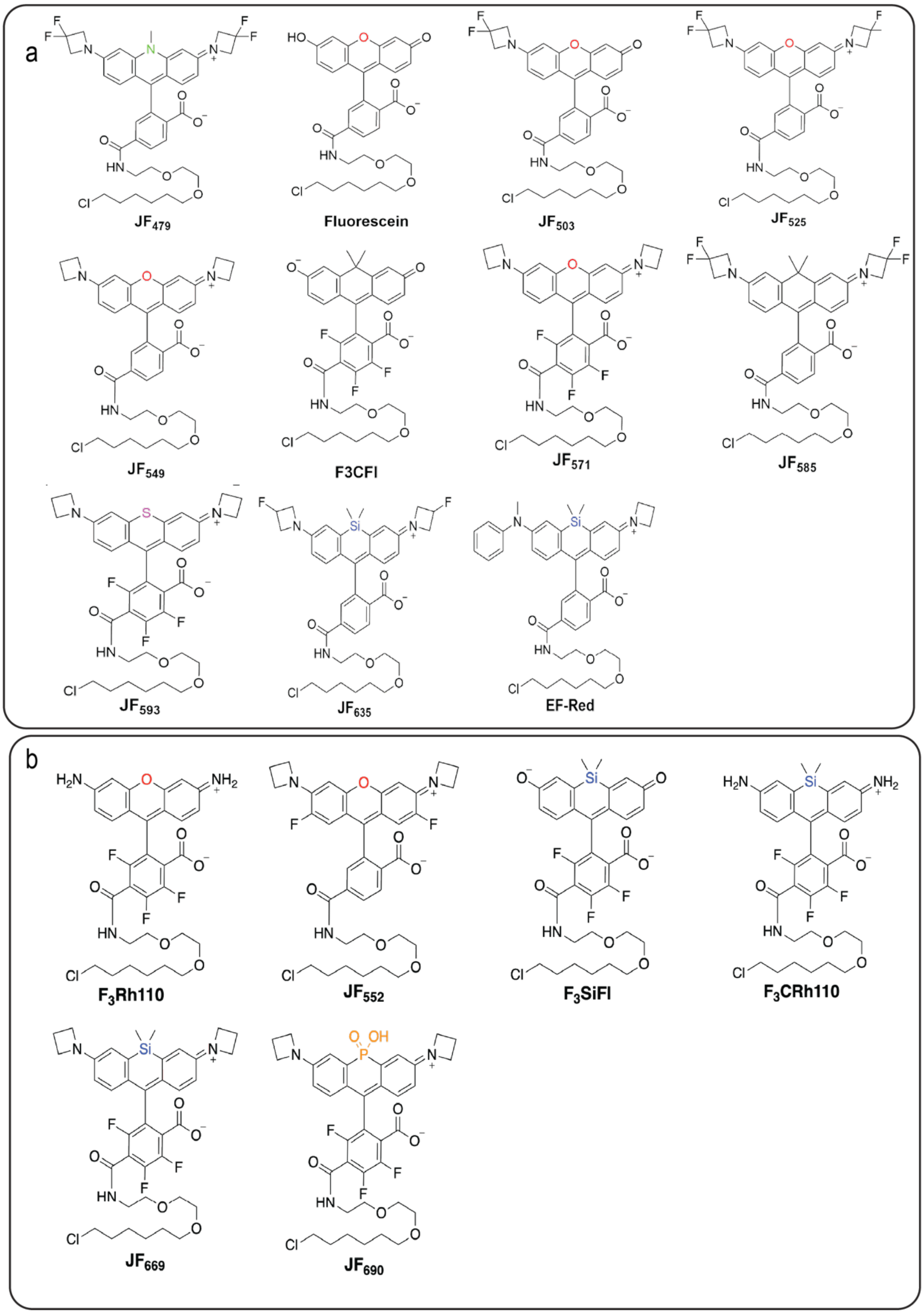



**Supplementary Fig. 1. Structures of the dyes.** **a**, Dyes characterised in the main figures (Figs. 2 and 3): JF479[26], fluorescein, JF503[25], JF525[25], JF549[24], F3CFl[27], JF571[26], JF585[25], JF593[26], JF635[25] and EF-Red (compound 20 in ref. [29]). **b**, Further dyes of the screening panel (Extended Data Table 2): F3Rh110[27], JF552[28], F3SiFl[27], F3CRh110[27], JF669[26], JF690[26] and JF630[30].

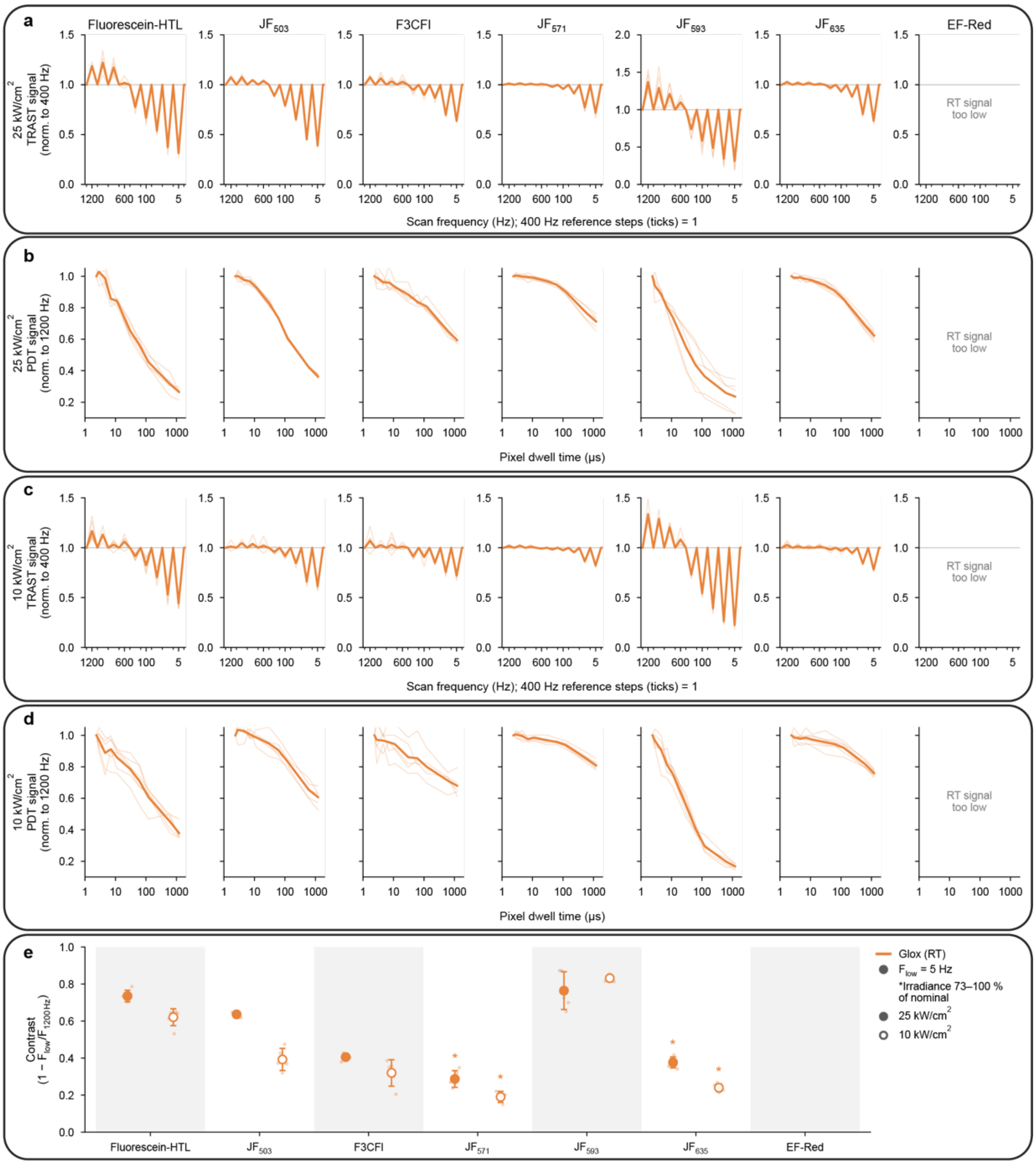



**Supplementary Fig. 2. Shelving of the dyes of Fig. 2 in oxygen-depleted buffer at RT. a,b**, TRAST curves normalised to the 400 Hz reference frames (a) and fluorescence intensity against dwell time (b) at 25 kW/cm$^2$ (RT, nominal) in Glox. **c,d**, As a,b at 10 kW/cm$^2$ (RT, nominal). **e**, Contrast, $1 - F(5\ Hz)/F(1200\ Hz)$, mean ± s.d. over repetitions (small points, single repetitions); filled markers, 25 kW/cm$^2$; open markers, 10 kW/cm$^2$. Thin lines, individual repetitions; thick lines, mean. EF-Red was not sufficiently fluorescent at RT for TRAST. *Irradiance estimated at 73-100% of the nominal value (JF571 and JF635, RT).

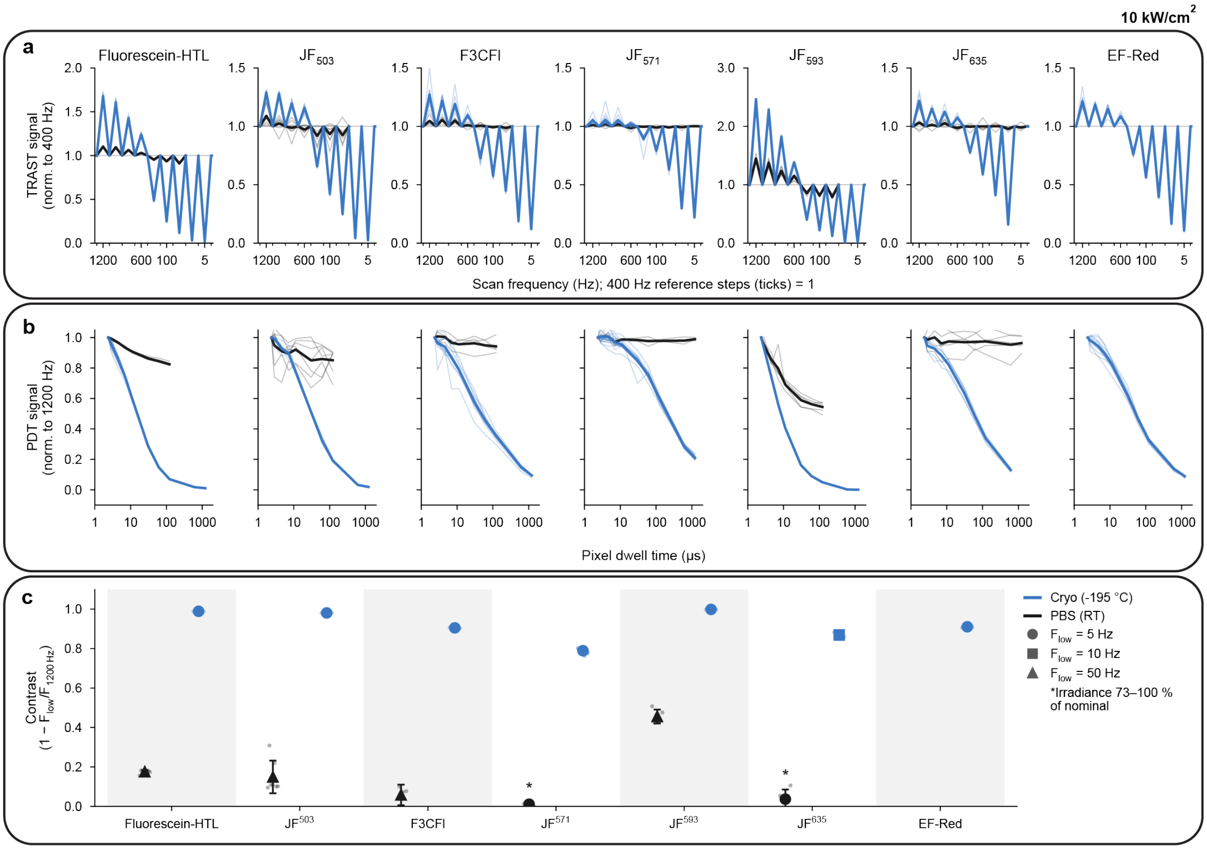


**Supplementary Fig. 3. Shelving of the dyes of Fig. 2 at 10 kW/cm$^2$ in PBS at RT and in vitrified cells.** As Fig. 2, at 10 kW/cm$^2$ (RT, nominal). **a**, TRAST curves. **b**, Fluorescence intensity against dwell time. **c**, Contrast, mean ± s.d. over repetitions; marker shapes show the lowest scan frequency (circles, 5 Hz; squares, 10 Hz; triangles, 50 Hz). Black, PBS; blue, vitrified cells. The PBS series of fluorescein, JF503, F3CFl and JF593 were acquired down to 50 Hz and the cryo series of JF635 down to 10 Hz. EF-Red was not sufficiently fluorescent at RT for TRAST. *Irradiance estimated at 73-100% of the nominal value (JF571 and JF635, RT).

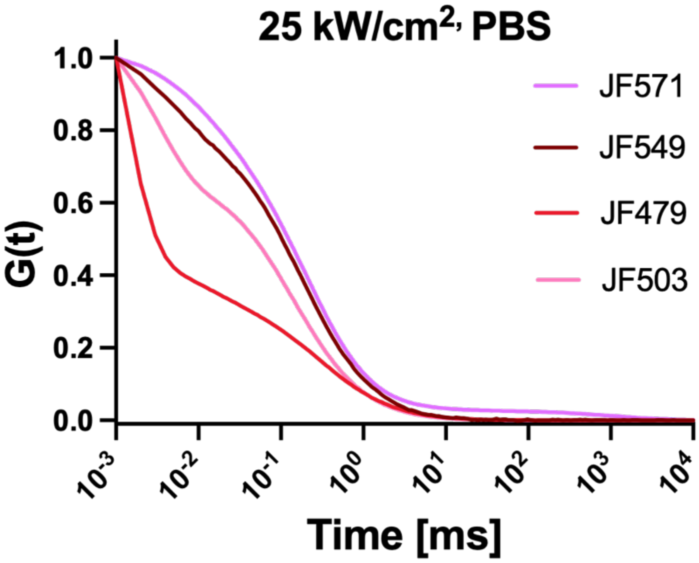


**Supplementary Fig. 4. Triplet behaviour at RT.** FCS autocorrelation curves of HaloTag-bound JF571, JF549, JF479 and JF503 in PBS at RT and nominal 25 kW/cm$^2$ (thin lines, data; thick lines, fits from 0.3 µs), normalised to the fit at 1 µs. Triplet amplitudes and lifetimes of all dyes at 10 kW/cm$^2$ are given in Extended Data Fig. 2.

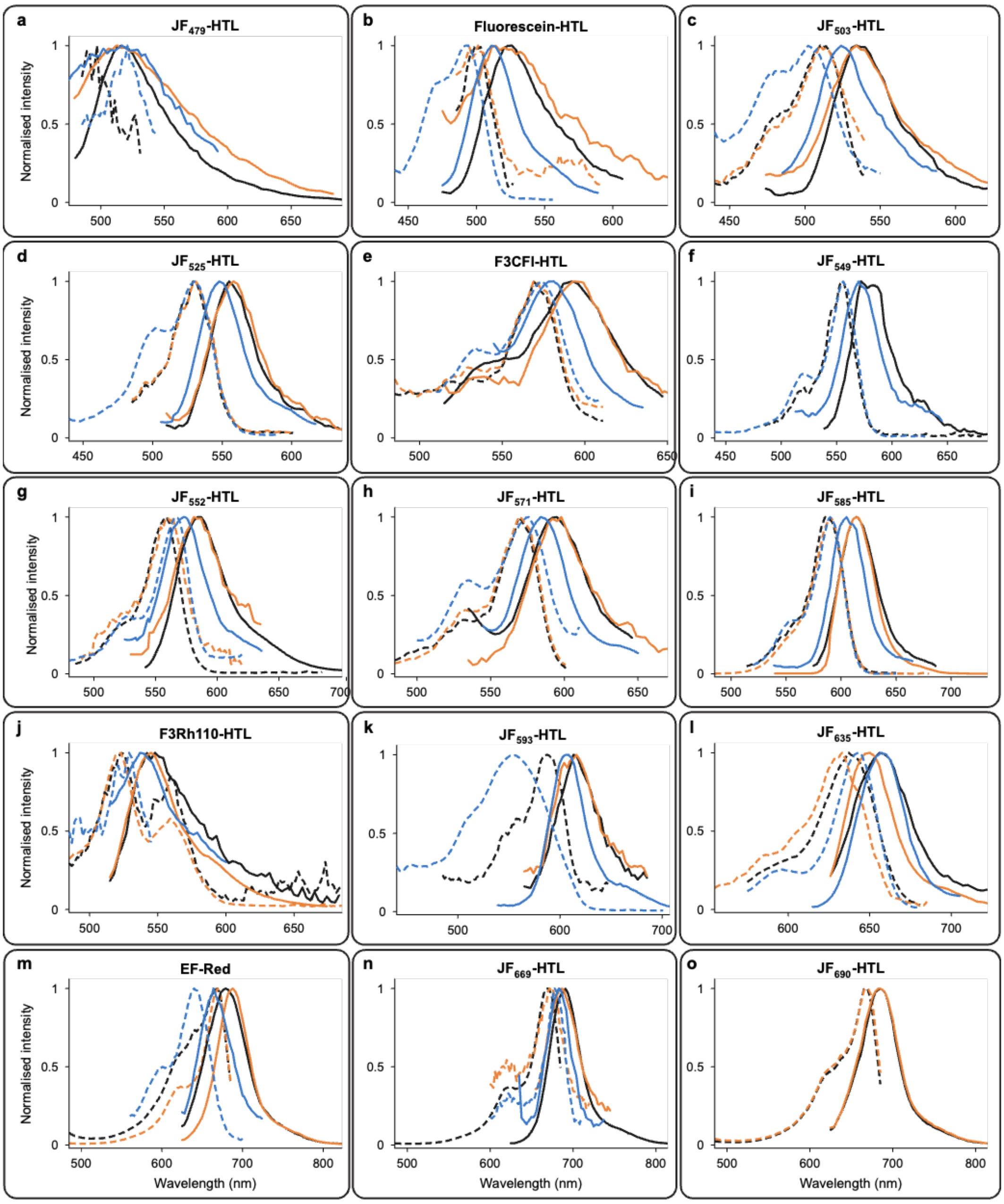


**Supplementary Fig. 5. Excitation and emission spectra at RT and in vitrified cells. a–o,** excitation (dashed) and emission (solid) spectra of the dye panel in cells. Black, PBS, RT; orange, Glox, RT; blue, vitrified cells. Each curve is the mean of n = 1–7 spectra, normalised to its maximum; emission values are plotted at the centre of each 30 nm detection window.

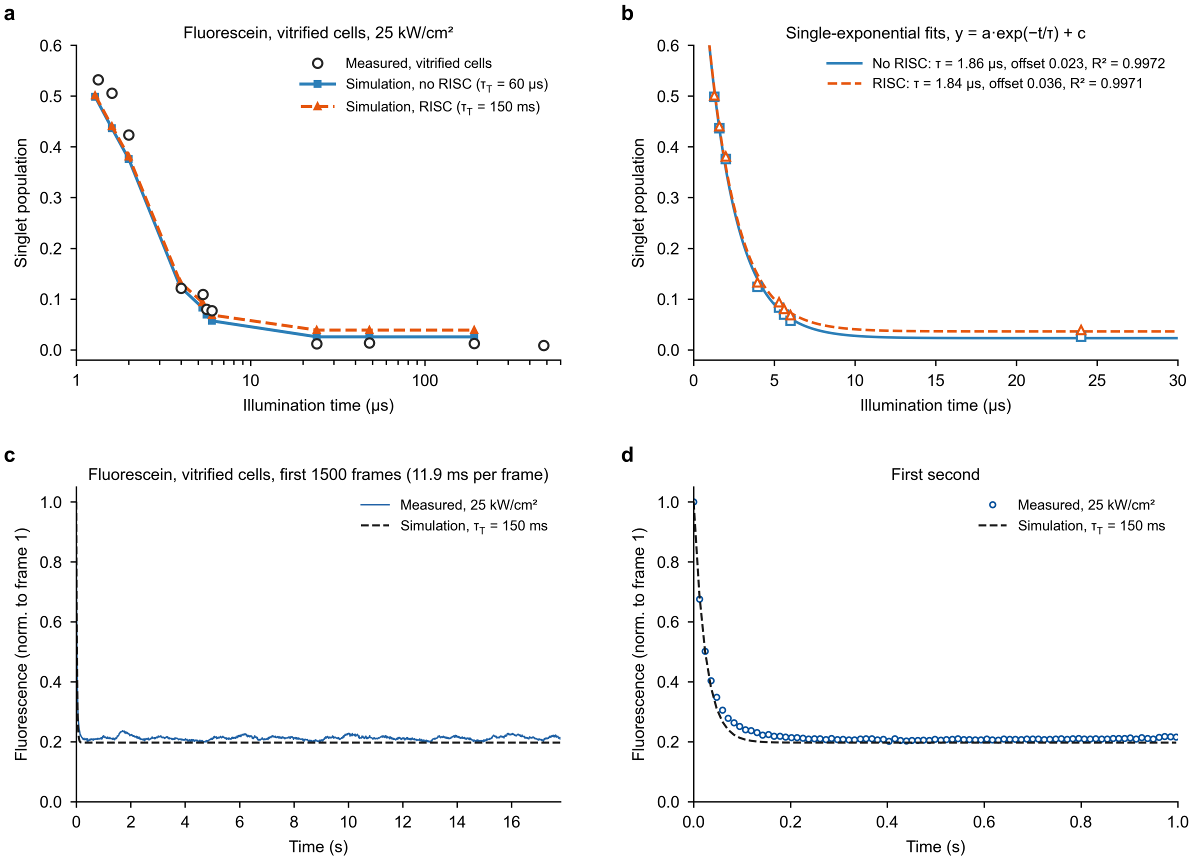


**Supplementary Fig. 6. Reverse intersystem crossing can make a long-lived triplet state appear short-lived under confocal illumination.** **a**, Singlet population of fluorescein in vitrified cells at 25 $kW/cm^2$ against illumination time (open circles, measured TRAST data) with three-state simulations without reverse intersystem crossing (RISC; triplet lifetime 60 µs; blue, solid) and with RISC from the triplet state during illumination (triplet lifetime without illumination 150 ms; orange, dashed). **b**, The two simulations (symbols) fitted with a single exponential, $y = a·\exp(−t/τ) + c$ (lines): without RISC, $τ = 1.86$ µs, $c = 0.023$, $R^2 = 0.9972$; with RISC, $τ = 1.84$ µs, $c = 0.036$, $R^2 = 0.9971$. Both cases are described equally well by a single exponential and cannot be distinguished by TRAST measurements alone. $τ$ represents here the equilibration time of the fluorescence intensity. **c,d**, Fast cryo-confocal time series of fluorescein in vitrified cells at 25 $kW/cm^2$ (cells expressing LifeAct-HaloTag labelled with fluorescein-diacetate-HTL; 256 × 128 pixels at 11.9 ms per frame, resonant bidirectional scanning, 148 ns pixel dwell, 488 nm; mean intensity of the labelled area minus background, normalised to the first frame), first 1,500 of 3,000 frames (c) and first second (d). Dashed lines, simulation with a triplet lifetime of 150 ms in the absence of illumination and no adjustable parameters: in each frame a bright molecule is shelved with probability 1 − exp(−k01ΦISC texp), with the excitation rate k01 of a, ΦISC = 0.032 and an effective exposure texp = 0.75 µs per frame, and returns to the ground state between frames with the triplet lifetime. The fluorescence reaches a steady state within about 0.3 s, at 21% of the first frame, and remains there for the whole series of 3,000 frames (35 s); fitting only the triplet lifetime gives 137 ms.

**a**

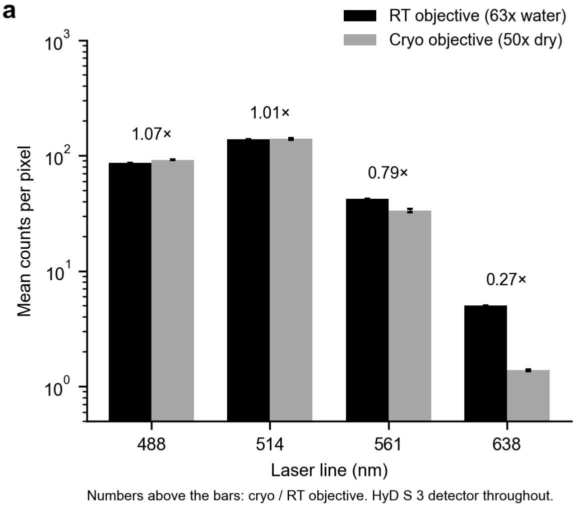



**b**

| Stack | Laser (%) | Frames | Mean | SD |
| --- | --- | --- | --- | --- |
| 488 nm RT objective | 2 | 100 | 86.05 | 0.26 |
| 488 nm Cryo objective | 2 | 100 | 91.96 | 0.55 |
| 514 nm RT objective | 2 | 100 | 137.8 | 0.81 |
| 514 nm Cryo objective | 2 | 100 | 139.4 | 2.6 |
| 561 nm RT objective | 1 | 100 | 42.14 | 0.13 |
| 561 nm Cryo objective | 1 | 100 | 33.3 | 1.2 |
| 638 nm RT objective | 100 | 100 | 5.014 | 0.029 |
| 638 nm Cryo objective | 100 | 100 | 1.377 | 0.023 |

**Supplementary Fig. 7. Signal with the RT and the cryo objective on a fluorescent test slide.** A fluorescent test slide (Thorlabs) was imaged at RT on the Stellaris Cryo microscope with the HC APO L U-V-I 63×/0.90 water objective used for RT brightness measurements (black) and the HC PL APO 50×/0.90 CRYO CLEM objective (grey) at the same laser settings (488 nm, 2%; 514 nm, 2%; 561 nm, 1%; 638 nm, 100%). **a**, Mean counts per pixel (mean ± s.d. of 100 frames); numbers above the bars give the ratio of the cryo to the RT objective. HyD S 3 detector throughout. **b**, Values.
